# Exercise Attenuates Oocyte-Mediated Transgenerational Transmission of Polyendocrine Metabolic Ovarian Syndrome-Like Traits in Mice

**DOI:** 10.64898/2026.12.22.776058

**Authors:** Haojiang Lu, Congru Li, Sanjiv Risal, Anja Dekanski, Hong Jiang, Yu Pei, Maria Manti, Claes Ohlsson, Eva Lindgren, Anna Benrick, Qiaolin Deng, Elisabet Stener-Victorin

**Affiliations:** Department of Physiology and Pharmacology, Karolinska Institutet, Stockholm, Sweden; Department of Clinical Science, Intervention and Technology, Division of Obstetrics/Gynecology, Karolinska Institutet, Stockholm, Sweden; Centre for Bone and Arthritis Research, Department of Internal Medicine and Clinical Nutrition, Institute of Medicine, Sahlgrenska Academy, University of Gothenburg, Gothenburg, Sweden; Department of Physiology, Sahlgrenska Academy, University of Gothenburg, Gothenburg, Sweden; School of Health Sciences, University of Skövde, Skövde, Sweden; Department of Molecular Biosciences, Wenner-Gren Institute, Stockholm University, Stockholm, Sweden

**Keywords:** PMOS, PCOS, inheritance, epigenetic, transgenerational, oocyte, sperm, metabolic

## Abstract

Polyendocrine metabolic ovarian syndrome (PMOS), formerly polycystic ovary syndrome (PCOS), runs in families, with androgens as key pathogenic factor; however, how PMOS is inherited remains unclear. By applying *in vitro* fertilization (IVF) and surrogacy, we isolated the role of germ cells in the inheritance of PMOS-like phenotypes, and we also investigated the effect of androgen receptor blocker and exercise on preventing such transmission. We found that PMOS-related liver steatosis and increased adiposity can be transgenerationally transmitted to second-generation females through the male germline and to males through the female germline. Transcriptomic investigations showed that stably and significantly inherited genes in the female germline were enriched in the metabolic dysfunction-associated steatotic liver disease pathway, mirroring the observed phenotype. More importantly, exercise before IVF not only protects donors but also prevents the transgenerational transmission of PMOS-associated metabolic phenotypes. Importantly, our findings provide phenotypic and transcriptomic evidence of germ-cell facilitated PMOS-associated metabolic traits’ inheritance and prevention.

## Introduction

Polyendocrine metabolic ovarian syndrome (PMOS),^1,2^ previously termed polycystic ovary syndrome (PCOS), affects 10–13% of women globally and is the leading cause of anovulatory infertility, with major comorbidities including type 2 diabetes, endometrial cancer, and depression.^3^ High androgen levels are a central pathogenic driver, and the syndrome is strongly familial: daughters of affected women have a fivefold increased risk of diagnosis,^4^ while sons face increased cardiovascular, metabolic, and psychiatric burdens.^5–8^ Twin studies estimate heritability at ∼70%,^9^ yet GWAS-identified susceptibility loci explain only ∼10% of this variance,^10,11^ leaving a large “missing heritability” gap that implicates epigenetic rather than purely genetic mechanisms.^12,13^

A compelling candidate for this missing heritability is the hyperandrogenic intrauterine environment. Women with PMOS exhibit elevated circulating androgens and anti-Müllerian hormone (AMH) levels during pregnancy,^14,15^ exposing the developing fetus, and critically, its germ cells, to androgen excess. In murine models, prenatal dihydrotestosterone (DHT) exposure reproduces PMOS-like reproductive, metabolic, and behavioral traits that propagate across three generations through both female and male lineages;^4,6,7,16,17^ prenatal AMH excess produces a comparable multigenerational phenotype in females primarily through inhibition of placental aromatase, resulting in gestational hyperandrogenism, with additional contributors from gonadotrophin releasing hormone (GnRH)-driven androgen elevation.^18,19^ Transgenerational transmission is accompanied by coordinated transcriptional and mitochondrial dysregulation in germ cells, along with altered DNA methylation.^4,6,7,16,17,20^ Notably, common transcriptomic and epigenetic signatures are detectable in the peripheral blood of both daughters and sons of women with PMOS, supporting conserved epigenetic inheritance in humans.^4,6^ Altered DNA methylation in oocytes at loci related to insulin secretion and AMPK signaling has been reported in association with this transmission, although a causal role has not been established and validation in metabolic target tissues is lacking.^17^ Restoration of these marks by caloric restriction in androgen-exposed donors prevents phenotype inheritance, identifying the oocyte epigenome as a causal and modifiable carrier of multigenerational PMOS susceptibility.^17^

A key unresolved question is whether androgen-exposed germ cells are sufficient to propagate PMOS-related traits in a transgenerational manner. Equally unknown and clinically relevant is whether the germline epigenome can be reprogrammed by treatment options to interrupt transgenerational transmission, a question with direct therapeutic relevance given that exercise and androgen receptor blockade improve symptoms in women with PMOS.^21,22^

Here, we address both questions using an IVF–surrogacy design that restricts transmission to the gametes. Oocytes from DHT-exposed donor females (F0) were fertilized with sperm from unexposed males and the embryos transferred into unexposed surrogate dams, removing any influence of the maternal hyperandrogenic environment during gestation and lactation. Germ cells from the resulting F1 females and males were then used in a second round of IVF and surrogacy to generate, through the female and the male germline respectively, an F2 generation with no direct exposure. In parallel cohorts, F0 donors were given access to voluntary exercise or treated with the androgen receptor blocker flutamide, to test whether either intervention modifies germline-mediated transmission.^23^ Metabolic and reproductive phenotypes were assessed in both sexes in each generation, and germ cell transcriptomes were profiled across generations to identify signatures that accompany transmission.

## Result

### PMOS-like metabolic and reproductive features of androgen-exposed F0 donors

To generate PMOS-like mice with androgen-exposed germ cells, female mice received subcutaneous DHT-pellets from 28 days of age (peripubertal), while controls received empty pellets (vehicle).^24–26^ A subset of DHT-exposed mice was also treated with flutamide or given free access to a running wheel. IVF was performed after 6 weeks on a subset of F0 donors to generate F1 offspring. After 10 weeks of DHT-exposure, the remaining F0 donors were phenotyped. Germ cells from F1 females and F1 males were used for IVF to produce female-germline F2 (fF2) and male-germline F2 (mF2) offspring, respectively. No further androgen exposure or intervention was applied beyond F0 (**Fig. 1A–B**).

**Fig. 1.**
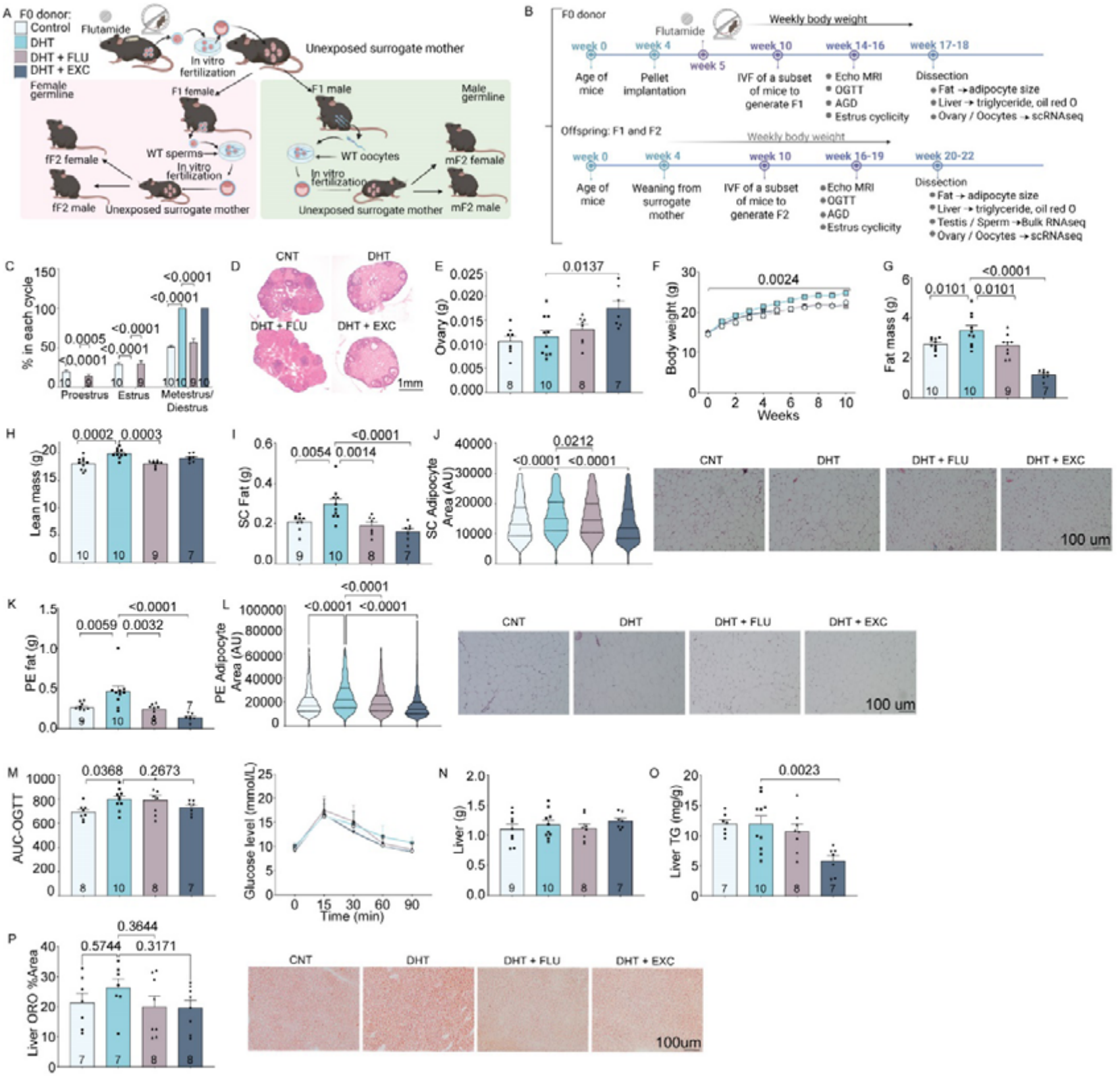
PMOS-like reproductive and metabolic features of androgen-exposed F0 donors. **A)** Schematic overview of the experimental design. Control = vehicle; DHT = implanted with slow-releasing DHT pellet; DHT + FLU = implanted with DHT pellet and a flutamide pellet; DHT + EXC = implanted with DHT pellet and housed in cages with running wheel. **B)** Detailed timeline of experimental procedures and phenotypic testing in F0 donors and of F1 and F2 generations. **C)** Estrus cyclicity of F0 donors. **D)** Representative hematoxylin-eosin stained images of F0 donor ovary morphology. **E)** Dissected ovary weight of F0 donors. **F)** Body weight development of F0 donors. (Control = 10, DHT = 10, DHT + flutamide = 10, DHT + exercise = 10). **G)** Body composition: fat mass of F0 donors measured with EchoMRI. **H)** Body composition: lean mass of F0 donors measured with EchoMRI. **I)** Weight of F0 dissected subcutaneous (SC) fat depot. **J)** F0 SC fat adipocyte size (Control = 6, DHT = 5, DHT + flutamide = 5, DHT + exercise = 5), and representative images of hematoxylin-eosin-stained SC fat. **K)** Weight of F0 dissected perigonadal (PE) fat depot. **L)** F0 adipocyte size (Control = 5, DHT = 4, DHT + flutamide = 3, DHT + exercise = 3), and representative images of hematoxylin-eosin-stained PE fat. **M)** Oral glucose tolerance test (OGTT) and calculated of area under the curve (AUC) and glucose measurement. **N)** F0 donor liver weight. **O)** Measured F0 liver triglyceride (TG) level. **P)** Representative oil-red-o (ORO) staining images of F0 donor livers and calculated lipid area.

As expected and consistent with our prior work, DHT-exposed F0 donors developed PMOS-like features including irregular cycles, polycystic ovarian morphology, elevated DHT levels (**Fig. 1C–E, Supplementary Table 1**), and increased anogenital distance (AGD).^22^ All reproductive features were prevented by flutamide but not by exercise, except for ovary weight, which was increased by exercise (**Fig. 1E**). Such observation is consistent with the effect of exercise on the reproductive function in women with PMOS, as demonstrated by a recent meta-analysis showing no significant improvement in menstrual irregularity.^27^

Metabolically, DHT-exposed F0 donors gained significantly more body weight and accumulated excess fat and lean mass (**Fig. 1F–H**). Increased fat mass, subcutaneous and perigonadal fat pad weights, and enlarged adipocytes were prevented by both flutamide and exercise (**Fig. 1G, 1I–L**). Increased lean mass was prevented only by flutamide (**Fig. 1H**). Glucose homeostasis was mildly impaired in DHT-exposed donors but not restored by either exercise or flutamide intervention (**Fig. 1M**). Despite no differences in liver weight or neutral lipid content determined by Oil Red O (ORO) staining area (**Fig. 1N, 1P**), total liver triglyceride content was reduced by exercise compared to the androgenized group (**Fig. 1O**).

### F1 and F2 offspring in the direct germline (fF2 females; mF2 males) show mild metabolic dysfunction

F1 female and male offspring showed no differences in fat or lean mass (**Supplementary Fig. 1A–B**). However, F1 females from the androgenized lineage showed a shift toward enlarged subcutaneous adipocytes, which was prevented in both the flutamide and exercise lineages, together with smaller perigonadal adipocytes (**Supplementary Fig. 1C, 1E**). Conversely, F1 males from the androgenized lineage had smaller subcutaneous but enlarged perigonadal adipocytes; both flutamide and exercise lineages prevented perigonadal adipocyte enlargement (**Supplementary Fig. 1D, 1F**). Glucose homeostasis (**Supplementary Fig. 1G–H**) and liver parameters (**Supplementary Fig. 3A–F**) were comparable across groups and lineages in F1 offspring.

Although no difference in fat or lean mass was present in F2 offspring measured with EchoMRI (**Supplementary Fig. 2A-B**), fF2 females from the androgenized lineage (similar to F1 females) exhibited enlarged subcutaneous adipocytes, which was reversed in the exercise lineage (**Supplementary Fig. 2C**), with no difference in perigonadal adipocytes (**Supplementary Fig. 2E**). mF2 males showed a trend toward reduced glucose tolerance in the androgenized lineage (**Supplementary Fig. 2H**), and notably, lower liver triglyceride content compared to controls (**Supplementary Fig. 3J–L**). fF2 females had heavier livers but no change in triglyceride content (**Supplementary Fig. 3G–I)**. Overall, the metabolic phenotype transmitted through the direct germline is mild but consistent.

**Sex-specific development of pronounced metabolic dysfunction in fF2 males and mF2 females is partly reversed by exercise.** The most striking metabolic phenotype emerged in F2 offspring of the opposite sex to the transmitting germline, fF2 males and mF2 females, indicating a sex-specific, cross-germline transmission pattern (**Fig. 2A–V**).

**Fig. 2.**
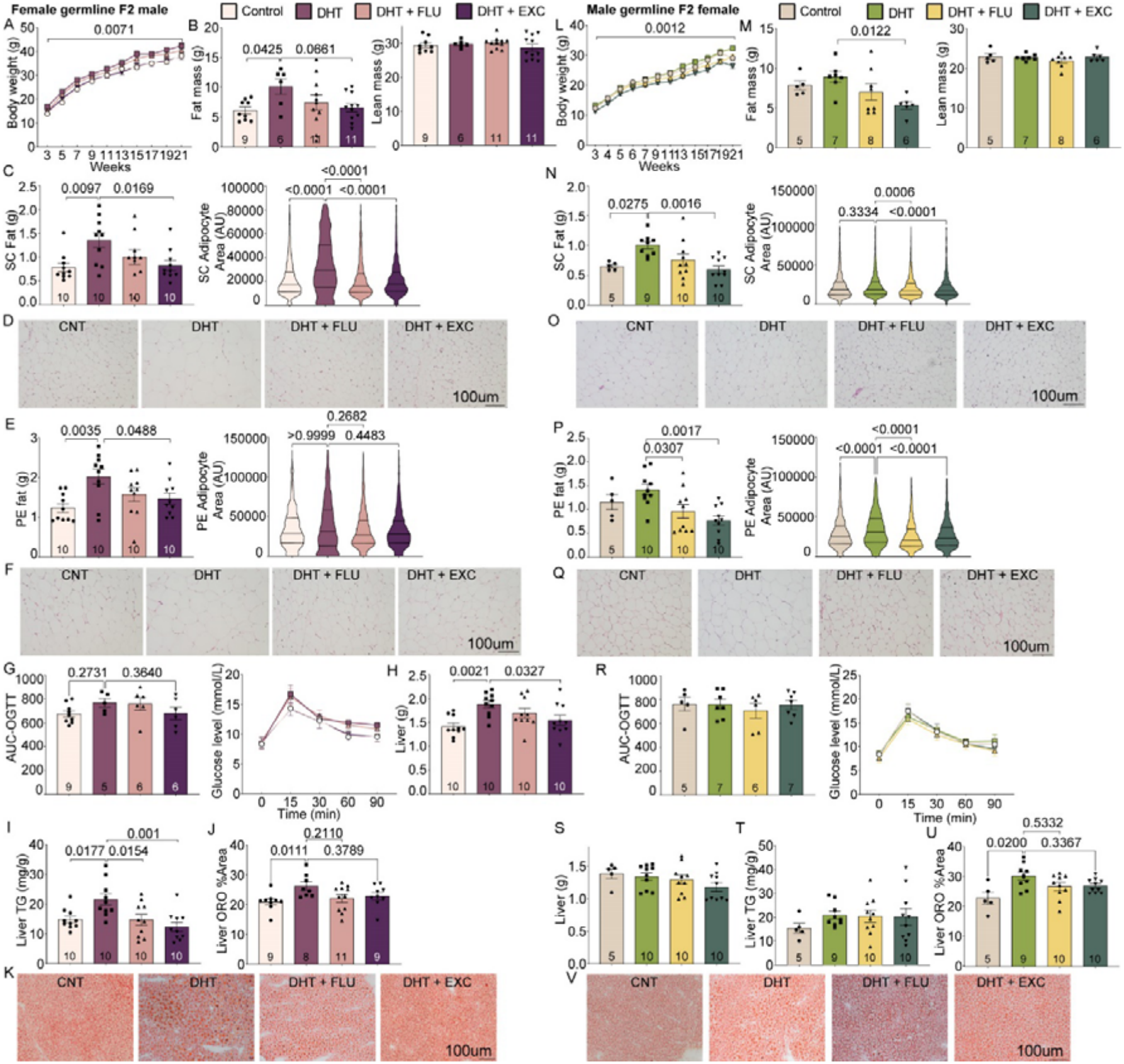
Androgen exposure induced increased adiposity and liver steatosis that can be transmitted by germ cells. **A)** Body weight development of fF2 males. (Control = 10, DHT = 10, DHT + flutamide = 10, DHT + exercise = 10). **B)** Body composition: fat and lean mass of fF2 males measured with EchoMRI. **C)** Weight of fF2 males dissected SC fat depot and adipocyte size (Control = 5, DHT = 5, DHT + flutamide = 4, DHT + exercise = 4). **D)** Representative images of hematoxylin-eosin-stained SC fat from fF2 males. **E)** Weight of fF2 males PE fat depot and adipocyte size (Control = 5, DHT = 5, DHT + flutamide = 5, DHT + exercise = 5). **F)** Representative images of hematoxylin-eosin-stained PE fat from fF2 males. **G)** fF2 male OGTT with calculated AUC and glucose measurement. **H)** Dissected liver weight from fF2 males. **I)** Measured liver triglyceride (TG) level of fF2 males. **J)** Measurement of liver lipid droplet area percentage in fF2 males from ORO staining. **K)** Representative liver oil-red-o (ORO) staining images from fF2 males. **L)** Body weight development of mF2 females. (Control = 5, DHT = 9, DHT + flutamide = 10, DHT + exercise = 10). **M)** Body composition: fat and lean mass of mF2 females measured with EchoMRI. **N)** Weight of dissected mF2 females SC fat depot and adipocyte size (Control = 4, DHT = 5, DHT + flutamide = 5, DHT + exercise = 4). **O)** Representative images of hematoxylin-eosin-stained SC fat from mF2 females. **P)** Weight of mF2 females PE fat depot and adipocyte size (Control = 5, DHT = 5, DHT + flutamide = 5, DHT + exercise = 5). **Q)** Representative images of hematoxylin-eosin-stained PE fat from mF2 females. **R)** mF2 female OGTT result with calculated AUC and glucose measurement. **S)** mF2 female dissected liver weight. **T)** Measured liver triglyceride (TG) level of mF2 females. **U)** Measurement of liver lipid droplet area percentage in mF2 female from ORO staining. **V)** Representative liver ORO staining images from mF2 females.

fF2 males from the androgenized lineage were heavier and exhibited increased fat mass and heavier subcutaneous and perigonadal fat depots; these effects were prevented in the exercise lineage (**Fig. 2A–E**). Subcutaneous adipocytes were enlarged in the androgenized lineage, but prevented by both flutamide and exercise, with no difference in perigonadal adipocyte size (**Fig. 2C-F**). Glucose homeostasis was unaffected (**Fig. 2G**). Strikingly, fF2 androgenized males developed a steatotic liver phenotype with heavier liver, elevated triglyceride content, and enlarged lipid droplets (**Fig. 2H–K**). This was largely restored by exercise and partially by flutamide.

mF2 females from the androgenized lineage also weighed more despite no difference in fat and lean mass (**Fig. 2L-M**), with heavier subcutaneous fat depots reversed by exercise (**Fig. 2N**). Exercise also decreased subcutaneous adipocyte size (**Fig. 2O**). The enlarged perigonadal adipocytes in the androgenized lineage were prevented by both flutamide and exercise, and both interventions decreased perigonadal fat depots (**Fig. 2P-Q**). Glucose homeostasis and liver weight and triglycerides were unaffected (**Fig. 2R–T**), yet mF2 androgenized females displayed accumulation of hepatic lipid compared to controls (**Fig. 2U–V**).

Together, these data demonstrate that androgen-induced metabolic dysfunction in F0 donors is transmitted to F2 offspring via the germline in a sex-specific manner, and the protective effect of exercise is preserved across generations.

### Androgen-driven reproductive dysfunction transmits via the fF2 males; flutamide exerts adverse transgenerational effects on male reproduction

F1 female offspring showed a completely normal reproductive phenotype across all lineages; anogenital distance (as expected given the absence of direct androgen exposure), estrus cyclicity, ovary morphology, weight, and sex hormone levels were all comparable (**Supplementary Fig. 4A–D**).

F1 males in the androgenized lineage had normal testis weight and sperm count. In contrast, both the flutamide and exercise lineages showed significantly reduced motile sperm, and the flutamide lineage also presented with severely abnormal testis morphology, with vacuolation and an absence of spermatozoa in the seminiferous tubules, alongside lower progesterone (**Supplementary Fig. 4E–H**), the latter in line with a previous observation.^28^

**In the female germline**, fF2 males from the androgenized lineage had reduced motile sperm and abnormal testis morphology with fewer spermatozoa, alongside a trend toward elevated testosterone and progesterone, with no changes in AGD or testis weight (**Fig. 3A–F**). Critically, neither flutamide nor exercise lineages prevented the sperm reduction or abnormal morphology, indeed these groups also showed testicular abnormalities (**Fig. 3C–F**). fF2 females had a fully normal reproductive phenotype (**Supplementary Fig. 5A–D**), although fertility function was not tested.

**Fig. 3.**
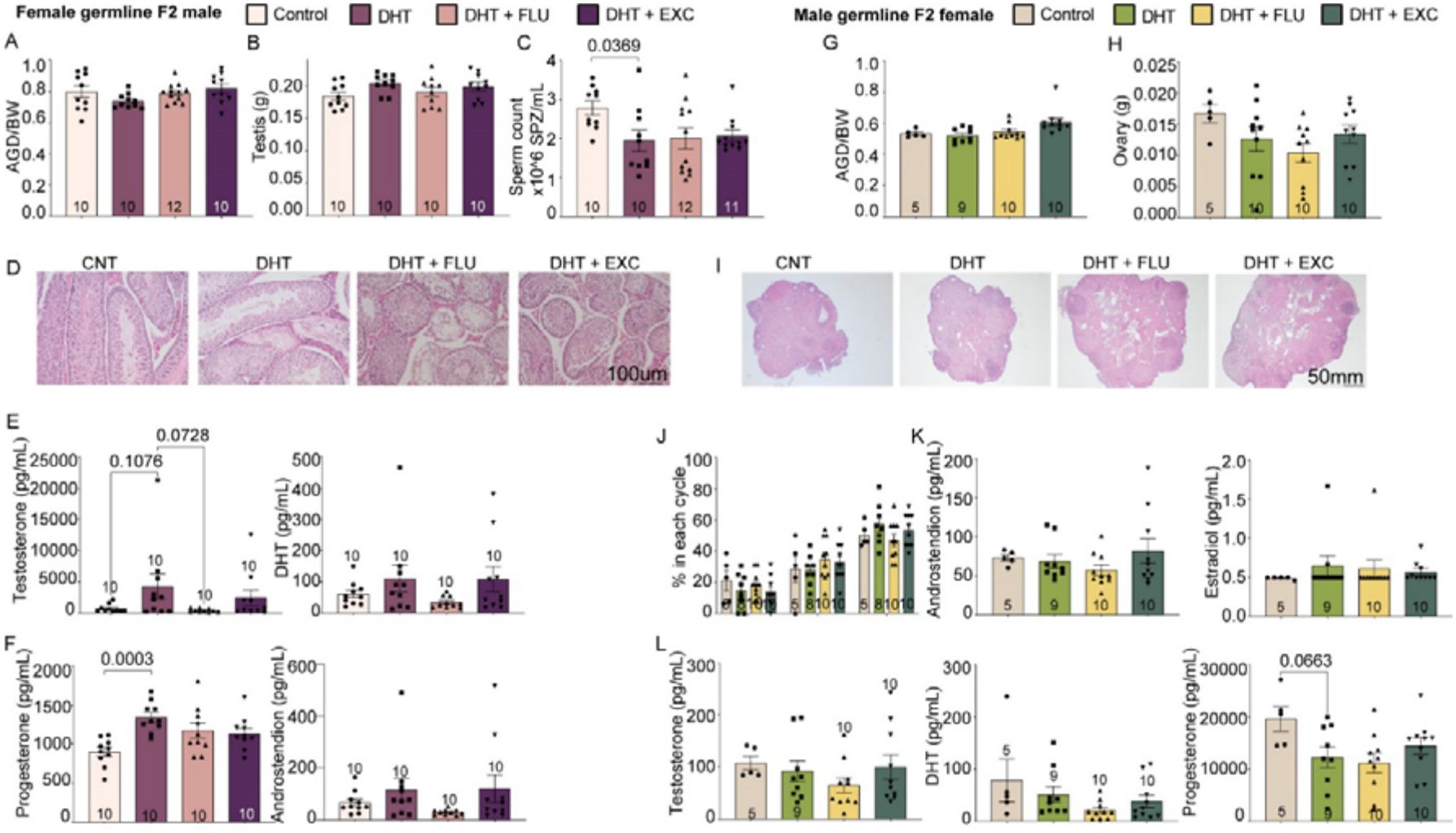
Flutamide treatment renders male offspring’s susceptibility to impaired reproductive organ development. **A)** Anogenital distance (AGD) normalized by body weight in fF2 male offspring. **B)** Dissected testes weight of fF2 males. **C)** Motile sperm count (after swim up assay) from fF2 males. **D)** Representative images of testes morphology from fF2 male offspring stained by hematoxylin and eosin. **E)** Serum testosterone and DHT concentrations measured by GC-MS in fF2 male offspring. **F)** Serum progesterone and androstenedione concentrations measured by GC-MS fF2 male offspring (Control = 10, DHT = 10, DHT + flutamide = 10, DHT + exercise = 10). **G)** AGD normalized by body weight in mF2 female offspring. **H)** Dissected ovary weight of mF2 females. **I)** Representative mages of ovary morphology from fF2 male stained by hematoxylin and eosin. **J)** mF2 female offspring estrus cyclicity result. **K)** Serum androstenedione and estradiol concentrations measured by GC-MS in mF2 female offspring. **L)** Serum testosterone, DHT and progesterone concentrations measured by GC-MS in mF2 female offspring (Control = 5, DHT = 9, DHT + flutamide = 10, DHT + exercise = 10).

**In the male germline**, mF2 males from the androgenized lineage unexpectedly had *more* motile sperm compared to controls, while the flutamide lineage showed the opposite, reduced motile sperm and severely abnormal testis morphology with markedly elevated circulating testosterone, androstenedione, and DHT (**Supplementary Fig. 5E–H**). mF2 females showed no reproductive abnormalities across lineages in terms of AGD, ovarian weight, morphology, cyclicity and sex hormone levels (**Fig. 3G–L**), although fertility function was not tested and thus it remains unclear if its affected.

In summary, androgen-induced reproductive dysfunction in F0 donors transmits via the female germline specifically to F2 males. While flutamide corrected reproductive dysfunction in F0, its detrimental effects on male reproductive function were inherited into the F2 generation especially through the male germline, a critical finding that warrants caution regarding the transgenerational consequences of androgen receptor blockade.

### Germ cell transcriptomics partially explains phenotype inheritance through the female germline, while exercise protection is robustly preserved through both germlines

To dissect the molecular mechanisms underlying germline transmission, we performed single-cell RNA sequencing (scRNA-seq) on MII oocytes from F0 donors, F1 females, and mF2 females, as well as bulk RNA sequencing on motile sperm from F1 and F2 males (**Fig. 4A**).

**Fig. 4.**
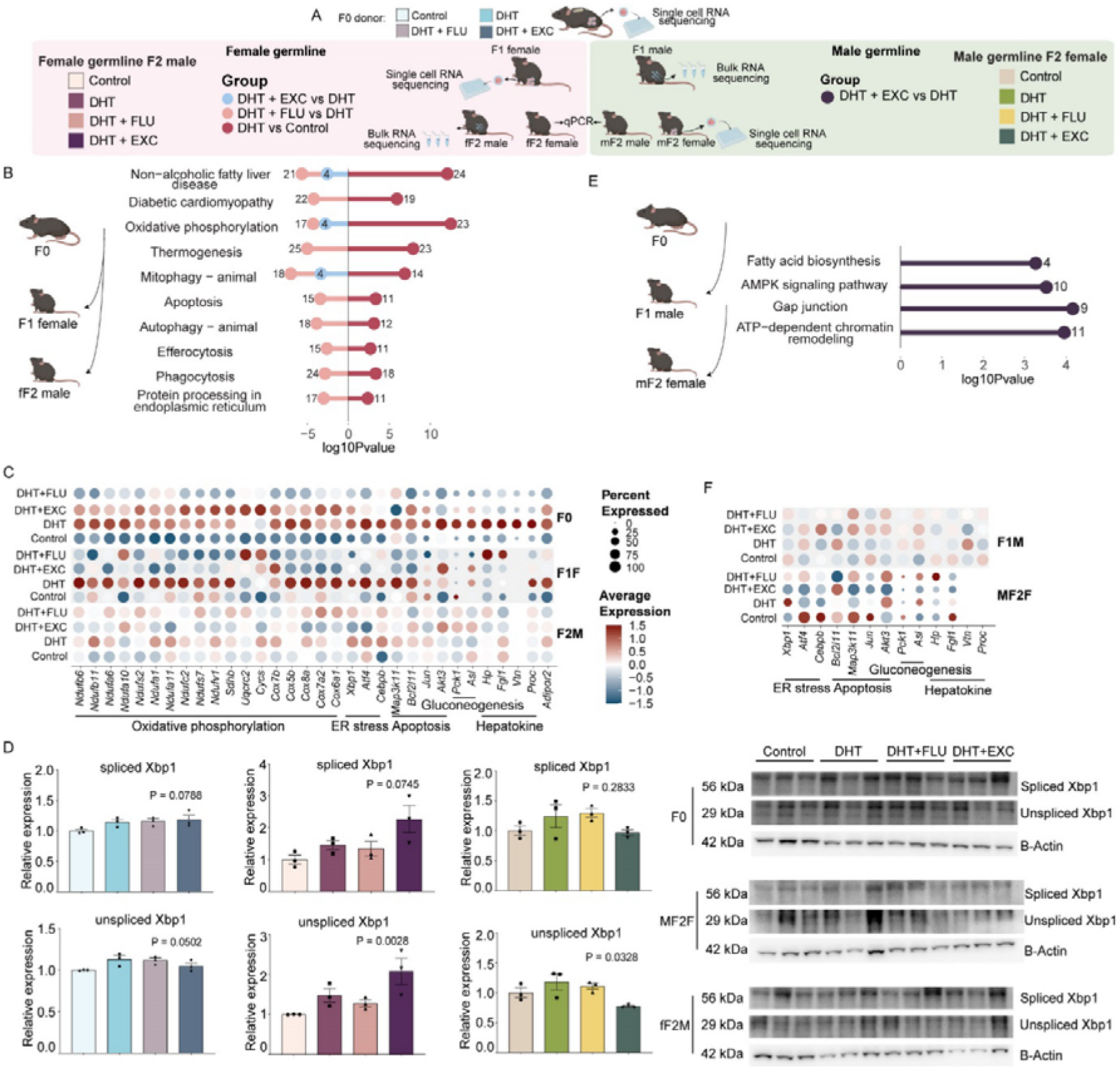
Transcriptomic alterations along the female and male germline germ cells across the generations. **A)** Schematic overview of the sequencing experiments across the generations. **B)** Selected KEGG analysis results of the stably transgenerationally inherited KEGG terms within the female germline. (Left) pattern of inheritance in the female germline. All comparisons are made between androgenized lineage and numbers next to the lollipop head indicates the number of genes enriched in the KEGG term. **C)** Dot plot of average gene expression of the genes involved in non-alcoholic fatty liver disease (currently known as MASLD) and liver development between different generations along the female germline. **D)** Western blot results of the relative expression level of spliced and unspliced Xbp1 in F0, fF2M and mF2F liver. The graphs show the densitometric quantification of the proteins, after subtraction from housekeeping protein, normalized to control. **E)** Selected KEGG analysis results of the stably inherited KEGG terms across generations within the male germline. (Left) pattern of inheritance in the male germline. All comparisons are made between androgenized lineage and numbers next to the lollipop head indicates the number of genes enriched in the KEGG term. **F)** Dot plot of average gene expression of genes involved in the liver steatosis related to ER stress, apoptosis, gluconeogenesis and hepatokine secretion. Figure **C** and **F** share the same scale for average expression scale and size of dots for percentage of cells expressed the certain gene.

Principal component analysis did not distinctly separate germ cells within generations across treatment groups (**Supplementary Fig. 6A**), suggesting the applied treatments are not a dominant source of variance in germ cell transcriptome. Significant differentially expressed genes (DEGs) were detected in all generations (**Supplementary Table 2**). To identify genes with expression patterns consistent with stable transgenerational inheritance through the female and male germline, we performed rank-rank hypergeometric overlap (RRHO) analysis^29^ along each germline, and identified stably inherited genes showed consistent up or down regulation in all three generations (**Supplementary Table 3**).

### Female germline: transcriptomic changes in metabolic dysfunction-associated steatotic liver disease (MASLD) correspond with the fF2 male phenotype

Along the female germline, we identified 502 upregulated genes and 570 down regulated genes that are stably inherited from F0 donors into both F1 oocytes and fF2 male sperms in the androgenized lineage (**Supplementary Table 3**, **Fig. 4B left**). The Kyoto Encyclopedia of Genes and Genomes (KEGG) pathways analysis revealed significant enrichment of inherited genes in non-alcoholic fatty liver disease (currently known as MASLD) pathway in the androgenized lineage and reversed by both treatments, directly mirroring the adiposity and hepatic steatosis phenotype observed in fF2 males (**Fig. 2 I-K, Fig 4B**). Additionally, KEGG pathways associated with diabetic cardiomyopathy, thermogenesis, apoptosis and mitophagy were all altered by the androgenized lineage, while flutamide treatment corrected all pathways, exercise only affected some of the pathways (**Fig. 4B**). In fact, all the above-mentioned pathways have already been demonstrated to be dysregulated in women with PMOS.^30–33^

Combining phenotypes and transcriptomic analysis of the androgenized lineage in female germline, liver steatosis was the only stably inherited feature backed up by the gene enrichment analysis of the germ cells. Therefore, we set out to identify the molecular mechanisms underlying the observed inheritance by plotting out genes involved in MASLD and liver development. Genes involved in multiple complexes of oxidative phosphorylation, ER stress and apoptosis were found to be significantly and persistently upregulated in androgenized germ cells of all generations, and exercise and flutamide interventions prevented such trends in F1 oocytes (**Fig. 4C**). Gluconeogenesis and hepatokine secretion related genes were also significantly upregulated in F0 oocytes of the androgenized lineage, although their expression patterns were less clear in the following generations (**Fig. 4C**). Indeed, the observed steatosis liver phenotype may be attributed to a complex interplay between increased lipogenesis driven by ER stress (*Xbp1, Atf4* and *Cebpb*)^34–37^, activation of the MLK3-JNK-Bim apoptotic axis (*Map3k11* and *Bcl211*)^38,39^, increased secretion of pro-steatotic hepatokines (*Vtn* and *Fgl1*)^40,41^; elevated gluconeogenesis (*Pck1* and *Asl*)^42,43^ and increased oxidative phosphorylation.^44^. To validate our hypothesis generated from the inherited germ cell gene expressions in the livers of all generations, we performed Western Blotting (WB) analysis on selected representative genes of each pathway. The androgenized lineage showed marked increase in both spliced and unspliced form of Xbp1 protein level in F0 and fF2M livers (**Fig. 4D**), while the fF1 liver showed similar Xbp1 expression across the groups (**Supplementary Fig. 8A, 8D**). Pck1 and most of the OXPHOS subunits also showed a slightly increased protein expression in androgenized lineage of F0 and fF2M livers but not in the F1F livers (**Supplementary Fig. 7B, 8A-F**), while Vtn expression is less conclusive (**Supplementary Fig. 7C**).

### Male germline: exercise protection is robustly and broadly preserved across generations

Along the male germline, we only identified 1 up regulated gene and 20 down regulated genes that were stably inherited through the F0-mF1-mF2 androgenized lineage (**Supplementary Table 3**, **Fig. 4E left**). Interestingly, 29 genes were inherited through the F0-mF1-mF2 androgenized lineage with a reversing transgenerational signature, mirroring the oscillatory phenotypic severity trajectory observed across the same three generations (**Supplementary Table 3**), however, no pathway was significantly enriched from these reversely inherited genes, indicating that they are only consequences of the oscillating phenotypes. Although KEGG pathway analysis failed to identify enriched pathways among the stably inherited genes from the androgenized lineage, the effect of exercise intervention seems to be more stably passed across the generations, leading to enrichment in fatty acid biosynthesis, AMPK signaling and ATP-dependent chromatin remodeling pathways (**Fig. 4E**). Indeed, the stably upregulated *Fasn, Acacb, Acsl3* and *Mecr* in the exercise lineage suggested a preservation of de novo lipogenic program, linking to the observed smaller, insulin-sensitive adipocytes^45–48^; while chromatin regulation facilitated by the upregulated *Dmap1* and *Macroh2a1* in the exercise lineage may help facilitate the inheritance across the generations^49,50^(**Supplementary Table 3**).

As no significantly enriched pathway was detected in the androgenized germline of the male lineage, and that they also exhibited steatotic liver phenotype in the mF2 females. We plotted the same liver related genes as in the female germline. Although increased expression of gluconeogenesis related gene (*Pck1, Asl*) was inherited in the androgenized lineage of both F1 sperms and mF2 oocytes, the genes in other pathways had rather unclear pattern of expressions (**Fig. 4F**). The protein expression level of the selected genes was also validated in the male germline. Unspliced Xbp1 seemed to have an increase in the androgenized lineage of mF2 female livers but not in the F1 females (**Fig. 4D**, **Supplementary Fig. 7A**). Pck1 expression level in androgenized lineage was higher than the exercise lineage in F1 males but the trend was lost in mF2 females (**Supplementary Fig. 7B**), while no significant difference on the expression level of Vtn and all the OXPHOS subunits were detected among the groups across the male germline (**Supplementary Fig. 7C-D, Supplementary Fig. 8A-F**).

Taken together, metabolic alteration especially liver steatosis is stably inherited by androgenized lineage through the female germline demonstrated by both observed phenotype, transgenerationally persistent transcriptomic alterations in germ cells and validated protein expressions in the liver. The possible mechanism behind this inheritance includes altered oxidative phosphorylation, ER stress induced lipogenesis and hepatokine secretion. The above-mentioned molecular mechanisms only partially explain the observed liver steatosis inheritance in the androgenized lineage of the male germline. Most strikingly, the protective effects of exercise are stably inherited transgenerationally through the male germline, and epigenetics, especially chromatin regulations may provide some insights into the improved metabolic phenotypes as observed.

### Transcription factors shaping F0 androgenized phenotypes overlap with PMOS-associated alterations in human oocytes

To identify upstream regulators that may help explain the observed phenotypes in each generation, we performed transcription factor (TF) enrichment analysis on the detected DEGs using the TFLink database^51^ and integrated our F0 mouse data with publicly available scRNA-seq data from oocytes of women with PMOS.

Twenty-eight TFs were differentially expressed in androgenized F0 donors (**Supplementary Table 4**), of which *Nfil3, Cebpb*, and *Xbp1* regulated the largest number of downstream DEGs (**Fig. 5A**). GO enrichment of *Nfil3* target DEGs revealed terms closely overlapping with the observed F0 androgenized phenotype (**Supplementary Table 4**), including steroid metabolism, hormone secretion, fatty acid metabolic process, glucose homeostasis and wound healing (**Fig. 5B**), identifying Nfil3 as a candidate transcriptional driver of PMOS-like phenotypes in this model. Critically, no significantly enriched TFs were detected in F1 germ cells. Only *Spi1* and *Rfx3* appeared in fF2 sperm and *Shox2* in mF2 oocytes as transcription factors (**Supplementary Fig. 6B-C**), indicating that androgen-driven TF dysregulation in germ cells is transient and not stably inherited across generations.

**Fig. 5.**
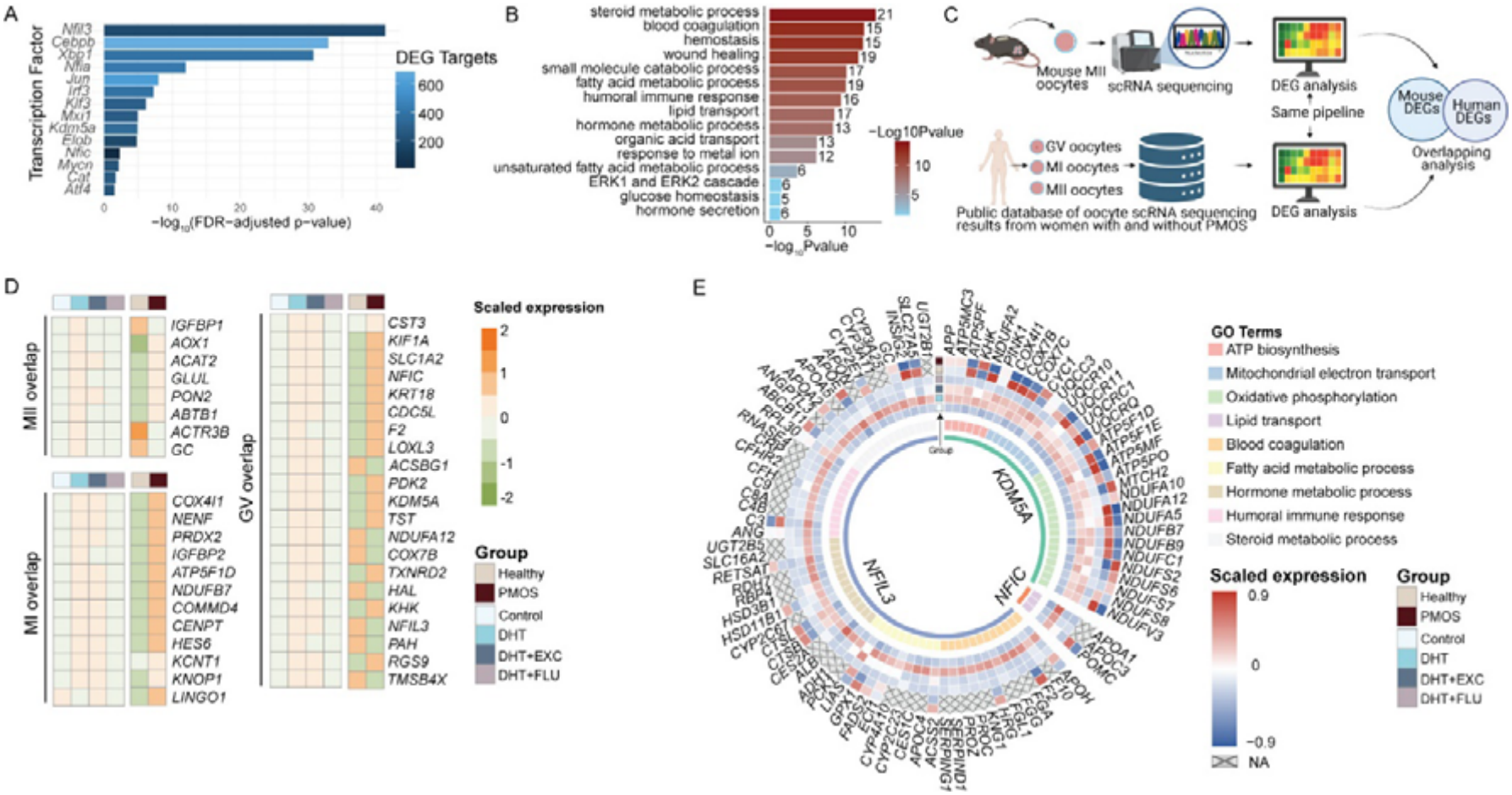
Transcription factors among the DEGs from mouse F0 MII oocytes are also detected in GV oocytes of women with PMOS. **A)** Bar plot showing the amount of DEGs that are regulated by the transcription factors detected among the DEGs from DHT *vs* Control comparison in F0 MII oocytes. P value is calculated from Fischer’s exact test for enrichment analysis. **B)** GO analysis results of DEGs regulated by Nfil3 in F0 donor MII oocytes. Numbers next to the bars illustrate number of DEGs enriched in the pathway. **C)** Schematic overview of the comparison of our mouse MII oocyte data to publicly available human GV, MI and MII oocyte data of healthy and women with PMOS. **D)** Heatmap of overlapped DEGs between F0 mouse MII oocytes (DHT *vs* Control) and human GV, MI and MII oocytes (PMOS *vs* healthy). **E)** Circular plot showing the GO terms enriched for the DEGs of F0 MII oocytes that are targeted by the 3 transcription factors (*Nfil3*, *Nfic* and *Kdm5a*) which are also detected in human GV oocytes.

### Overlap with human PMOS oocyte transcriptomics

To assess clinical relevance, we integrated two publicly available scRNA-seq datasets from metaphase (M)II, MI, and germinal vesicle (GV) oocytes of women with PMOS (PRJNA600740^52^; GSE155489^53^) and re-analyzed them using the same pipeline as the mouse data (**Fig. 5C, Supplementary Table 5**). GV oocyte analysis was performed exclusively on GSE155489 due to higher data quality. Overlapping DEGs between human and F0 mouse MII oocytes numbered eight (MII), twelve (MI), and twenty-one (GV) (**Fig. 5D**).

Most importantly, three transcription factors differentially expressed in MII oocytes of the androgenized lineage, *Nfil3, Nfic*, and *Kdm5a*, were also differentially regulated in GV oocytes of women with PMOS (**Fig. 5D**). GO analysis of their target genes revealed distinct functional roles: *NFIL3* and *NFIC* targets were enriched in hormone and metabolic regulation, while *KDM5A* targets were enriched in ATP synthesis, mitochondrial function, and oxidative phosphorylation (**Fig. 5E**). Those targeted processes were not only implicated in oocyte quality, but also in possible regulation of the offspring’s liver health. Of note, the upregulated expressions of *Khk*, *Pdk2* and *krt18* in F0 androgenized mouse and human PMOS GV oocytes (**Fig. 5D**) points to a possible link to the development of liver steatosis phenotype in the offspring.^54–56^ *Nfil3* also contributes to the development of liver steatosis,^57^, however, its expression level differs between mouse and human oocytes, suggesting a possible protective mechanism developed during human oocyte maturation process. On the other hand, *Igfbp2* showed increased expression in androgenized mouse oocytes and human PMOS oocytes, suggesting a possible epigenetic mechanism developed in oocytes to tackle the increased risk of liver steatosis.^58^

Several transcription factors showed concordant changes in oocytes from androgen-exposed mice and from women with PMOS, identifying candidates for future functional studies. However, these transcription factors are not stably propagated to subsequent generations, suggesting that other epigenetic regulations are involved in transgenerational inheritance. However, common genes contributing to development and protection of ectopic lipid accumulation in the liver were detected in oocytes of both androgenized mice and women with PMOS, suggests a possible link between germ cells transcriptomic with offspring health and identifying candidates for future functional studies.

## Discussion

Mounting evidence implicates *in utero* androgen or AMH exposure in the transgenerational inheritance of PMOS-related reproductive and metabolic dysfunction in both sexes. However, previous studies could not disentangle germ cell contributions from confounding maternal factors, such as obesity, placental environment, lactation, and microbiome transmission. Using a peripubertal DHT-induced PMOS-like mouse model combined with IVF-mediated germline transmission, we show that elevated androgens reprogram the germline transcriptome, and that this is accompanied by transgenerational metabolic dysfunction independently of somatic or developmental maternal effects.

Our central finding is that metabolic dysfunction is transmitted through the germline to the F2 generation via both the maternal and the paternal lineage. Unlike in our previous study with maternal hyperandrogenism where both PMOS-related reproductive and metabolic disturbances were inherited across the generations,^4^ our study suggested that the two components of the syndrome are transmitted via different routes. While the metabolic features transmit partly through germ cells, reproductive phenotypes are more dependent on the *in utero* environment. The most severely affected offspring in the current study, were F2 males from the female germline and F2 females from the male germline, a cross-sex pattern not previously reported in transgenerational models of PMOS. Similar sex- and lineage-specific patterns have, however, been described in other models. After maternal high-fat diet, increased body size was inherited only by third-generation females of the paternal lineage, and imprinted loci in the offspring liver were proposed to contribute.^59^ Another maternal high-fat diet study identified sexually dimorphic phenotypes in third-generation males and females of the paternal lineage, and proposed sex-specific differences in germ cell maturation, plasticity and placental programming as possible contributors.^60^ In the maternal lineage, maternal undernutrition led to more severe insulin resistance in F2 males than in F2 females.^61^ The liver of male offspring from the female germline also appears to be particularly vulnerable to metabolic challenge, as shown after protein restriction during lactation,^62^ which is in line with the more pronounced hepatic steatosis in fF2 males than in mF2 females in our study. Taken together, this sex-specific inheritance may reflect interactions among imprinted loci, X-linked epigenetic programming and lineage-specific chromatin remodeling, as proposed in models of maternal prenatal stress and paternal diet.^63–66^ Notably, the increased fat mass, adipocyte hypertrophy and hepatic lipid accumulation observed in affected F2 offspring were attenuated in the exercise lineage and partially attenuated in the flutamide lineage, suggesting that the germline-transmitted effects of androgen exposure can be modified by lifestyle intervention.

A notable feature of the inheritance pattern is the relative sparing of the F1 generation, both phenotypically and transcriptomically, despite pronounced F2 manifestations. This “generational skipping” phenomenon has been observed across multiple transgenerational paradigms,^67^ including high-fat diet and maternal stress models,^60,68^ and likely reflects transient protective epigenetic buffering in F1 germ cells that is lost in subsequent generations.^13,23,69^ Additionally, maternal vinclozolin exposure has led to mild phenotype in the intergenerational offsprings but strong abnormalities in the transgenerational offspring.^70^ However, the phenotypically silenced intermediate generations from gestational exposures may be explained by reprogramming of the established epimutations in somatic cells, and persistent germline epimutations contribute to transgenerational inheritance.^70^ Because our IVF design excludes maternal *in utero* reprogramming in F1, the re-emergence of metabolic dysfunction in F2 must arise from persistent epigenetic marks established in F0 donor germ cells that escape reprogramming during gametogenesis.^71^ A contrasting study using prenatal androgen exposure with IVF reported pronounced metabolic phenotypes with impaired glucose tolerance, elevated adiposity, and hepatic steatosis in both F2 and F3,^17^ suggesting that somatic cell reprogramming induced by the maternal hyperandrogenic environment is an independent and additive contributor to multigenerational disease transmission.

Transcriptomic profiling of oocytes showed that F0 donor phenotypes, and their reversal by exercise and flutamide, are reflected in the germline transcriptome, with exercise exerting strong protective effects transmitted through both maternal and paternal lineages. Importantly, transcription factor dysregulation, including upregulation of Nfil3 (E4bp4), was detected in F0 oocytes and in GV oocytes from women with PMOS, but these changes were not inherited by offspring, consistent with broad transcriptional resetting after fertilization.^72^ Nevertheless, Nfil3 warrants further investigation: it coordinates hepatic lipid synthesis, absorption, and catabolism, and has recently been identified as a driver of metabolic dysfunction-associated steatotic liver disease,^73^ a phenotype present in F0 donors and inherited transgenerationally in our model. However, it is worth noting that transcriptomic alterations in germ cells are only suggestive and associative and do no guaranty functional changes in the target organ. Therefore, we are proposing a hypothesis, but the exact mechanism warrants further investigations.

To assess the clinical relevance of our study, we compared our transcriptomic findings in F0 oocytes with oocytes at different stages from women with PMOS and identified shared gene signatures. Notably, among the shared genes, the transcription factor *NFIL3* was identified, along with *IGFBP2, KHK*, and *PDK2*, which together are linked to adverse liver health.^55,58^ However, because oocytes from women with PMOS are rarely donated for research, publicly available datasets were available only from two research groups in China. The fact that the human oocyte data derive from small sample numbers and at different stages of development, exclusively from patients of Asian origin, and were generated using different sequencing platforms may limit the translational relevance of the current study. Therefore, the comparison with human oocytes provides us some exploratory and supportive evidence for our observations in mice but does not serve as validation purpose. In addition, a mouse model was used in the present study, as in much of the existing literature.^4,6,7,18,19^ Whether a comparable transgenerational pattern occurs in the granddaughters and grandsons of women with PMOS remains to be established and will require long-term follow-up of existing birth cohorts.

Steatotic liver phenotype and increased adiposity are two of the most stably inherited phenotypes observed through both the male and female germlines, and KEGG analysis of RRHO-identified, stably inherited germ cell genes showed significant enrichment of the MASLD pathway in the female germline, suggesting that altered transcriptomic expression in germ cells may be associated with offspring liver health. Indeed, the concept that altered lipid homeostasis in oocytes can facilitate the transgenerational inheritance of lipid accumulation and altered OXPHOS in the brains and livers of offspring was proposed in mice with advanced maternal age.^74^ Although based on a different model, the findings of this study closely resemble our discoveries of dysregulated OXPHOS and a steatotic phenotype in the liver, suggesting that lipid droplets and their oxidative capacity may be one of the underlying causes of our observed phenotypes. To validate the germ cell transcriptomic findings at the protein level in the actual target organ, Western blotting of Xbp1, Pck1, Vtn, and OXPHOS subunits was performed, representing disrupted ER stress–induced lipogenesis, gluconeogenesis, pro-steatotic hepatokine secretion, and oxidative phosphorylation pathways.^37,40,43,44^ Although trends of upregulation in the androgenized lineage are observed, the small sample size prevents us from drawing causal conclusions. These data are therefore consistent with the involvement of the above-mentioned pathways in the establishment and inheritance of the liver steatosis phenotype, but the causal mechanism requires further investigation.

During the generation of exercise-treated PMOS-like mouse models, each mouse was housed individually in an open-lid transparent cage with access to running wheels due to safety concerns, but all mice subjected to the exercise intervention were kept in the same room with controlled light and temperature. Although the exercise-lineage mice lacked physical contact with other mice, they retained olfactory, auditory, and visual contact with them and are therefore not considered to have been completely isolated.^75^ It has been demonstrated that mice housed in open-lid transparent cages perceive their surroundings and notice mice in neighboring cages.^76^ In addition, it is only F0 exercise lineage that were housed singly, all offsprings were group housed. However, we could not exclude that the housing strategy may have contributed to some of the effects attributed to exercise.

Exercise intervention in F0 donors not only rescued donor phenotypes but also stably modified the germ cell transcriptome, conferring resistance to the development of MASLD in the female germline and enhancing fatty acid biosynthesis in the male germline. Transcriptionally, exercise exerts its effects by modulating oxidative phosphorylation and ER stress-related gene expression in the female germline. Such effects of exercise on liver health have been established in mice fed a high-fat diet.^77^ Additionally, gestational exercise was found to improve the liver health of both first-generation and second-generation offspring exposed to a dam high-fat diet by modulating mitochondrial respiration pathways. ^78–81^ Our findings, together with the observation that the effect of maternal exercise on improving high-fat diet-induced metabolic health was transmitted to second-generation offspring, suggest that the germ cell transcriptome acts as a carrier of exercise-induced protective effects. More importantly, the exercise lineage of both fF2 males and mF2 females exhibited improved metabolic phenotypes compared to the androgenized lineage, confirming a programming effect of maternal exercise on transgenerational inheritance. Furthermore, epigenetic regulation may also be involved in facilitating such transgenerational inheritance. Sperm microRNAs and altered DNA methylation patterns have been identified as mediators of paternal exercise inheritance of metabolic health ^82^, while maternal exercise preserves DNA methylation fidelity in developing embryos.^83–85^ The broader epigenetic landscape, including small non-coding RNAs and chromatin accessibility,^23^ likely mediates this inheritance and requires systematic characterization. This speculation is further supported by the upregulation of *Dmap1* and *Macroh2a1* in the exercise lineage, which facilitates copying of DNA methylation patterns during replication,^50^ and chromatin accessibility,^49^ respectively. However, our experimental set up cannot distinguish whether such protective effect comes from exercise per se or the relative energy deficit, as suggested by a previous study that caloric restriction induces oocyte DNA methylation alteration, which in turn confers improved metabolic health in the offspring. To address the contribution of epigenetic programming, direct analysis of the epigenome of both germ cells and the liver of different generations would provide a clear mechanistic view into this inheritance, and future experiments are needed to address this issue. Regarding how to apply exercise to best manage PMOS-related symptoms and reduce the risk of metabolic disorders in future offspring, no single type or intensity of exercise has been found to be clearly more beneficial than others according to the newest guideline,^86^ but the beneficial effects of different forms of exercise have been widely demonstrated.^87^

The antiandrogenic drug flutamide partially reversed both phenotypic and transcriptomic alterations in F0 donors; however, it also caused significant adverse effects on male reproductive development, including abnormal testicular morphology and reduced sperm count, which were transmitted across generations through the paternal germline. Male reproductive tract development requires the presence of androgen during gestation, whereas the female reproductive tract develops independently of androgen,^88^ therefore any preserved effects induced by flutamide would affect male reproduction more than female. Although flutamide is clinically used to manage PMOS-related hirsutism, current guidelines require co-administration with effective contraception.^86^ Our data extend this caution: even preconception antiandrogenic exposure can have lasting consequences for male germline development and reproductive function in offspring, warranting careful risk-benefit assessment in women of reproductive-age and future long-term follow-up studies for the reproductive function of sons of women with PMOS if inadvertent exposure occur.

To generate the PMOS-like mice model, we employed home-made DHT pellet despite a lower androgen dose than the commercial pellet,^25^ the current dose enabled establishment of PMOS-related reproductive and metabolic features in the F0 generation. Compared with models that include the full maternal hyperandrogenic environment, IVF-derived offspring in our study showed attenuated phenotypes, consistent with previous oocyte-transfer experiments in diet-induced obesity and hyperglycemia models that demonstrated germline-mediated inheritance of metabolic traits^17,65^. This attenuation confirms that the maternal *in utero* environment amplifies, but does not fully account for, PMOS-related transgenerational transmission; germ cells are necessary but not sufficient for full phenotypic penetrance. We speculate that androgen exposure induces stable epigenetic alterations in oocytes, possibly through DNA methylation and/or histone modification, that resist developmental reprogramming and bias offspring metabolism toward lipid accumulation and adiposity. In the case of women with PMOS, both maternal environment and alteration in germ cell genetics and epigenetics contribute to the inheritance of PMOS-related disease phenotypes to the offspring, understanding of how each component contributes to the transmission helps future identification of treatment options.

In summary, we provide direct evidence that elevated androgens reprogram the germline to drive transgenerational transmission of PMOS-related metabolic dysfunction through both maternal and paternal lineages, independent of the maternal environment. The germline transcriptome reflects this reprogramming and its partial reversal by exercise, with exercise-mediated benefits particularly heritable through the paternal germline. Importantly, our data show that this transgenerational cycle is not permanent: exercise can partially reverse germline reprogramming and attenuate heritable metabolic dysfunction, offering an accessible, non-pharmacological strategy to interrupt intergenerational disease propagation. Defining the precise epigenetic marks, including small RNAs, differential DNA methylation, and chromatin remodeling, that persist through reprogramming to propagate PMOS-related phenotypes will be essential for developing targeted interventions to break this cycle of transgenerational metabolic disease.

## Method

### Ethical approval

All animal experiment was approved by Swedish board of Agriculture (Jordbruksverket, ethical approval number: DNR865-2019, DNR20485-2020). Animal care and procedures were performed in accordance with guidelines specified by European Council Directive and controlled by Comparative Medicine Biomedicum (KM-B), Karolinska Institutet, Stockholm, Sweden.

### Animals

Three-week-old C57Bl/6J female mice were purchased from Janvier Labs (Le Genest-Saint-Isle, France). Mice were housed five per cage with maintained temperature (22◦C) and humidity (55– 65%) at a 12/12 h light/dark cycle and fed in house chow diet. Mice were randomly divided into 4 groups; Control, dihydrotestosterone (DHT), DHT+flutamide (FLU) and DHT+exercise (exercise). At 4 weeks of age, minor surgery on the back region was performed under light analgesia, and 10mm empty pellet (control) or dihydrotestosterone (DHT) containing pellet were implanted. In the FLU group, mice were implanted with a 90-day continuous-release pellet containing 25mg flutamide (Innovative Research of America, Sarasota, FL, USA) at the same time. In the exercise group, one week after pellet implantation, mice were moved to open cages with running wheel and were single housed. On average, each mouse assigned to exercise group ran 5.36km per day (with an SEM of 0.46). One set of female donors were exposed for metabolic, reproductive and behavioral testing as described below when mice were 14-16 weeks of age. Phenotypic testing of F1 and F2 offspring were performed at 16-22 weeks of age.

#### Pellet preparation

DHT pellets were prepared according to previously published protocol.^25^ Briefly, Dow Corning Silastic tubing (0.04 mm inner diameter × 0.085 mm outer diameter; Fisher Scientific, Hampton, NH) was filled with DHT (5α-androstan-17β-ol-3-one; A8380, Sigma-Aldrich) to 10mm in length, 2 mm medical adhesive silicone (Factor II, Lakeside, AZ) was used to seal the tube on both sides. For control pellets, 14mm empty pellets were sealed directly. Pellets were incubated in saline for 24 hours at 37◦C for equilibration before insertion.

#### In vitro fertilization (IVF)

At 10 weeks of age, mice were superovulated prior IVF by intraperitoneally injection of 0.1mL HyperOva (CARD HyperOva, KYD-010-EX, Cosmo Bio Co.,LTD). 50 hours later mice were injected with 7.5 IU human chorionic gonadotropin (hCG) (Pregnyl 5000IE, Merck Sharp & Dohme AB, Stockholm, Sweden). 13 hours after hCG injection, oocytes were collected from the ampulla, collected oocytes from the same donor group were pooled together and put into the same pre-incubated fertilization medium containing sperms from wildtype males for fertilisation. Fertilization took 3-4 hours in an incubator (37◦C, 5% CO2). The denuded oocytes were then collected and washed then incubated overnight to obtain 2-cell stage embryos. The obtained 2-cell stage embryos were pooled and transplanted into foster mothers on chow diet at KCTT, Karolinska Institutet. The number of oocytes/donor, fertilized embryos and degraded embryos were recorded (**Supplementary Table 1**). F2 from female germline were generated by using female F1 oocyte fertilized with wild type male sperm. F2 from male germline were generated with male F1 sperm to fertilize wild type oocytes. To produce biological and technical replicates, 2 to 4 rounds of IVF sessions were performed to generate F1 and F2 generation separately; in each IVF session, 1 to 4 surrogate mothers or 2 male donors were used. Due to the pooling of collected oocyte, we unfortunately cannot trace the offspring to the individual donors but only to their surrogate mothers.

#### Reproductive phenotype assessments

In donor mice, 7 weeks after pellet implantation, mice were subjected for estrus cyclicity assessment for 16 consecutive days. Estrus phase was assessed by vaginal smear and cytology as previously described.^4^ When the offspring were born, F1 and F2 offspring when tested for the age of vaginal opening and first estrus by continuously checking vaginal smear from day 22 until a first estrus phase was observed. The anogenital distance (AGD) was also assessed in offspring at 23, 30 and 50 days of age.

#### Histological analysis of ovary and testis

Ovaries or testes from F0 donor and all offspring were dissected and fixed in 4% PFA overnight, dehydrated and embedded in paraffin. The ovary was sectioned at 8um thickness and testes at 5mm thickness and subjected for haematoxylin & eosin staining (H&E). One or two representative images were taken per section with a light microscope at ×10 magnification (Zeiss Axioplan).

#### Metabolic assessments

F0 donor mice were subjected for metabolic assessments 7 weeks after pellet implantation. All offspring metabolic phenotypic testing were done when they reached 16 weeks of age.

#### EchoMRI

Magnetic resonance imaging scans (EchoMRI, TM, Houston, TX, USA) were used to assess fat and lean mass.

#### Oral glucose tolerance test (OGTT)

Prior to OGTT, mice were fasted for 6 hours; at the time of testing tail blood was collected for measuring blood glucose with One tough ultra-2 glucometer at time 0, 15, 30, 60 and 90 mins after 20% glucose challenge. Blood was also collected at 0 and 15 mins after glucose introduction to assess insulin levels with Ultra-Sensitive Mouse Insulin ELISA Kit 90080 (Crystal Chem Inc., Downers Grove, IL, USA).

#### Serum hormone levels

Circulating testosterone, DHT, estradiol, progesterone and androstenedione were measured in serum of F1 to F3 female offspring using GC-MS assay as previously described.^89^

#### Adipocyte size measurement

Subcutaneous and parametrial adipose tissue was dissected and fixed in 4% PFA, then prepared for paraffin sectioning. Tissue was sectioned with 5um thickness and 1 section was collected every 30um. Three animals were used in each group. Slides were stained with H&E and one to two representative images were taken per section with a light microscope at 20X magnification (Zeiss Axioplan, Germany). The adipocyte size was quantified using CellProfiler, the pipeline used for cell size measurement was attached in the supplementary. Identified cells with an area < 100 AU or bigger than biggest control adipocytes were removed. Four images per individual was used for analysis whenever possible. 40X representative images were taken with an inverted microscope (Olympus IX73, Olympus).

#### Liver triglycerides and Oil Red O (ORO) staining

Liver triglyceride level was measured as previously described.^4^ Briefly, 100mg of liver was put in 5% NP-40 in water and homogenized with Qiagen tissue lyzer. Lysate was heated at 95◦C for 5 mins then centrifuged for 2 mins at 13,000g. The resulting supernatant was removed, and lysate diluted 10 times before applying the TG kit Randox (TR210, Crumlin) for TG level detection.

Frozen liver pieces were embedded in OCT for fixation and stored in -80◦C until processing. 10um sections were obtained with cryo-sectioning (machine). 5-6 sections were collected from each sample, 3 samples/group were taken for analysis. ORO staining was performed as previously described.^90^ 20x images were taken with light microscope (Zeiss Axioplan, Germany).

#### Tissue collection

At the end of phenotypic assessments, mice were subjected to tissue collection. Two hours fasting was performed before dissection, and tissue weight was recorded after collection.

Tissues were frozen directly after collection with liquid nitrogen and stored in -80◦C.

#### Western blotting

50mg of liver was cut from snap frozen livers then put in RIPA lysis buffer (65mM Tris (pH 7.4), 150mM NaCl, 5mM EDTA, 1% NP-40, 0.5% Na-deoxycholate, 0.1% SDS, 10% glycerol, 1mM PMSF, 1x phosphatase inhibitor, 1x protease inhibitor) for homogenization with beads. The homogenates were solubilized for 2 hours on ice then centrifuged at 12000g for 20 mins at 4°C. Supernatant was collected and the protein concentration was measured with Pierce Bradford Plus Protein Assay Kit (Thermo Fischer Scientific). Protein extract were diluted to 3ug/ul then mixed with NuPAGE^TM^ Sample Reducing Agent and NuPAGE^TM^ LDS Sample Buffer. 19.5ug of proteins in 10ul volume per sample were loaded onto NuPAGE^TM^ precast gels, and transferred onto PVDF transfer membranes (all from Thermo Fisher Scientific). Membranes were incubated with primary antibodies (Vitronectin, 66398-1-lg, Proteintech; Pck1/2, 16754-1-AP, Proteintech; Xbp1, ab220783, Abcam; Total OXPHOS rodent WB antibody cocktail, ab110413, Abcam) overnight at 4°C. Horseradish peroxidase-conjugated secondary antibodies were incubated for 2 hours at room temperature. All antibodies were diluted in 0.1% PBS-Tween20 containing 5% milk, except for OXPHOS antibodies which were diluted in 0.1% PBS-Tween20 containing 1% milk. The Western blots were developed using SuperSignal West Femto maximum sensitivity substrate (Thermo Fisher Scientific) according to the manufacturer’s instructions. Densitometric quantifications were performed using ImageJ. Statistical test used for all Western blotting quantification is Kruskal-wallis test with Dunn’s multiple correction, all groups were compared to the DHT group.

#### MII oocyte collection

Mice were superovulated with 0.1ml HyperOva and 7.5 IU hCG as described earlier and MII oocytes were collected as previously described.^4^ Briefly, 16 hours after hCG injection, female mice were dissected and cumulus oocyte complex was released from oviduct ampulla into M2 medium (M7167, Merck) containing 0.3mg/ml hyaluronidase (H3884, Merck). Single MII oocyte was then carefully isolated from cumulus cells and collected in GpC methylase reaction buffer.^91^ After incubation at 37◦C for 15 mins, 5ul of RLT buffer was added to the reaction and the mix was stored at -80◦C until library construction.

### Smart-Seq2 single cell RNA sequencing library preparation

cDNA libraries for oocytes were generated using the RNAseq part of single cell NMT protocol after separation of genomic DNA.^91^ Briefly, mRNA of MII oocytes were separated from genomic DNA using pre-prepared beads, then reverse transcribed to cDNA. Resulting cDNA were amplified with KAPA Hifi 2x Readymix (KAPA Biosystem) for 18 cycles then purified with 1x AMPure XP beads. Quality check was performed using an Agilent 2100 BioAnalyser (Agilent Technology) to assess quality and quantity of the cDNA library. Then cDNA was tagmented using Nextera XT library preparation kit and amplified for 10 cycles. The cDNA library was sent to Novogene for RNA sequencing.

### Sperm collection and RNA extraction

Sperm was collected after termination of the mice with swim-up method. Briefly, the cauda epididymis was dissected out and minced with a scalpel in 500ul of sperm preparation buffer containing EBSS (ThermoFisher Scientific), BSA (ThermoFisher Scientific) and Hepes (ThermoFisher Scientific). The sperm suspension was then transferred to a 15ml round bottom tube then carefully topped up with an additional 1500ul of sperm preparation buffer. The tube is then placed into an incubator of 37°C at 45-degree angle for 2 hours to allow swimming up of motile sperm. After incubation, 1200ul of the sperm suspension was collected for further analysis and freezing down. To extract the sperm RNA, TRIReagent (Sigma) with beta-mercaptoethanol (Sigma) and ReliaPrep RNA Miniprep Systems (Promega) were used.

### Prime-Seq bulk RNA sequencing library preparation

cDNA libraries from F1M and F2M sperm were generated using the Prime-Seq protocol.^92^ The sperm RNA was extracted with TRIReagent (Sigma) and ReliaPrep RNA Miniprep Systems (Promega). The extracted RNA was normalized to 10ng/ul, and 40ng/sample was used for library construction. Reverse transcription was done with Maxima H Minus Reverse Transcriptase (ThermoFisher Scientific) and preamplification was performed with KAPA HiFi 2X ReadyMix (Roche). The resulting cDNA product was normalized to 7ng/ul, then library constructed with NEBNext Ultra II FS DNA Library Prep Kit (New England Biosciences) according to the Prime-Seq protocol. The cDNA library was sent to Novogene for RNA sequencing.

### Bioinformatics

#### Smart-Seq2 single cell RNA sequencing mapping and quantification

Raw demultiplexed fastq files were merged and processed using zUMIs (v2.9.7c) with STAR (2.7.10a) to generate expression profiles. Reads were mapped against GRCm39 and were quantified with gene annotations from GENCODE GRCm39.

#### Prime-Seq bulk RNA sequencing mapping, quantification and gene expression analysis

Raw demultiplexed fastq files were trimmed and processed using zUMIs (v2.9.7c) with STAR (2.7.10a) to generate expression profiles. Reads were mapped against GRCm39 and then quantified with gene annotations from GENCODE GRCm39. DESeq2 was used for differential analysis, genes are considered as DEGs if they have P < 0.05 and log2 foldchange >1.

#### Public human PMOS oocyte data analysis

Human PMOS MI, MII and GV single cell RNAseq oocyte data were downloaded from PRJNA600740^52^ and GSE155489.^53^ Reads were mapped against GRCh38.p14 then quantified with gene annotations from GENCODE GRCh38.p14. DESeq2 was used for differential analysis, genes are considered as DEGs if they have adjusted P < 0.05 and log2 foldchange >1. Each dataset was analyzed separately using the same analysis pipeline, comparing PMOS with control oocytes within the same study, and the comparison with the mouse data was made only at the level of the resulting DEG gene lists, using one-to-one orthologs.

#### Gene expression analysis

With the obtained RNA quantification matrices, cells with low gene expression (<3000) and high mitochondrial contents (>10%) were excluded. Principal component analysis and Spearman correlation were calculated based on log2 normalized variance stabilized transformed counts. Then DESeq2 was used for differential expression analysis, F0 and MF2 genes considered as DEGs have significance of log2 foldchange >1, adjusted P < 0.05; while F1F genes were considered as DEGs with adjusted P < 0.05 and log2 foldchange >0.58. All analysis were performed with RStudio (version 4.4.3) on Windows. RRHO analysis was performed using RRHO2 package in RStudio with all detected genes from each generation. Pathway enrichment analysis was performed with ClusterProfiler (version4.14.6) in RStudio.

### Statistical analysis

Two-way repeated measure ANOVA was used for body weight development, and analysis was performed in SPSS. For all group comparisons were one-way ANOVA with Turkey post hoc test or Kruskal-wallis test with Dunn’s test used. All statistics were done using GraphPad Prism (version 8.4.3) for Windows. Data are presented as mean values ± s.e.m and differences were considered statistically significant when P < 0.05.

### Data and materials availability

All data are available in the main text or in supplementary materials. The source data supporting the findings are provided in BioStudies and will be publicly available upon publication of this paper under accession number: S-BSST3099. The raw data for the RNA sequencing output of this paper are provided in GEO database under accession: GSE354844 and GSE354867 and will be publicly available upon publication.

## Acknowledgement

We thank all the input we received regarding sequencing data analysis and Western blotting from Dr. Camille Gauthier, Dr. Tanja Turunen, Dr. Sandro Schmidli and Gustaw Eriksson. We thank The Metabolic Phenotyping Centre at the Strategic Research Program (SRP) in Diabetes at Karolinska Institutet. This work was supported by Swedish Medical Research Council: project no. 2022-00550 (ESV); Distinguished Investigator Grant – Endocrinology and Metabolism Novo Nordisk Foundation: NNF22OC0072904 and project grant: NNF25OC0104784 (ESV) Diabetes Foundation: DIA2022-708 and DIA2024-860 (ESV); the Regional Agreement on Medical Training and Clinical Research between the Stockholm County Council and the Karolinska Institutet ALFMedN FoUI-973699 and FoUI-1000330 (ESV), Karolinska Institutet Doctoral Education (KID) 2020-00990 and 2023-01283 (ESV).

## Author contributions

H.L. designed the study, performed the transgenerational mouse data collection, performed molecular analyses, analyzed the data, prepared the figures, performed and analyzed the single cell RNA sequencing and bulk RNA sequencing data and wrote the manuscript. C.L. was involved in transgenerational mouse data collection, sequencing data analysis and manuscript preparation. S.R., A.D. and M.M. were involved the molecular analysis. H.J. and Y.P. was involved in the sequencing analysis. C.O. performed the serum sex steroid analyses with GC-MS. E.L. performed the mouse and human molecular data analyses. A.B., was involved in the study design, interpretation of the results, and preparation of the manuscript; E.S-V. and Q.D. designed the study, analyzed the data, prepared the figures, and wrote the manuscript. All authors read and approved the final version of the manuscript.

## References

1. Teede, H.J., Khomami, M.B., Morman, R., Laven, J.S.E., Joham, A.E., Costello, M.F., Patilf, M., Rees, A., Berry, L., Cree, M.G., et al. (2026). Polyendocrine Metabolic Ovarian Syndrome (PMOS), the new name for Polycystic Ovary Syndrome: a multistep global consensus process. Lancet.

2. Teede, H., Morman, R., Dokras, A., Khomami, M.B., Piltonen, T., Norman, R., and Stener-Victorin, E. (2026). Naming in medicine: how disease nomenclature shapes diagnosis, research and patient lives. Nature medicine. 10.1038/s41591-026-04456-w.

3. Stener-Victorin, E., Teede, H., Norman, R.J., Legro, R., Goodarzi, M.O., Dokras, A., Laven, J., Hoeger, K., and Piltonen, T.T. (2024). Polycystic ovary syndrome. Nat Rev Dis Primers 10, 27. 10.1038/s41572-024-00511-3.

4. Risal, S., Pei, Y., Lu, H., Manti, M., Fornes, R., Pui, H.P., Zhao, Z., Massart, J., Ohlsson, C., Lindgren, E., et al. (2019). Prenatal androgen exposure and transgenerational susceptibility to polycystic ovary syndrome. Nature medicine 25, 1894–1904. 10.1038/s41591-019-0666-1.

5. Crisosto, N., Echiburu, B., Maliqueo, M., Luchsinger, M., Rojas, P., Recabarren, S., and Sir-Petermann, T. (2017). Reproductive and metabolic features during puberty in sons of women with polycystic ovary syndrome. Endocr Connect 6, 607–613. 10.1530/EC-17-0218.

6. Risal, S., Li, C., Luo, Q., Fornes, R., Lu, H., Eriksson, G., Manti, M., Ohlsson, C., Lindgren, E., Crisosto, N., et al. (2023). Transgenerational transmission of reproductive and metabolic dysfunction in the male progeny of polycystic ovary syndrome. Cell Rep Med 4, 101035. 10.1016/j.xcrm.2023.101035.

7. Risal, S., Manti, M., Lu, H., Fornes, R., Larsson, H., Benrick, A., Deng, Q., Cesta, C.E., Rosenqvist, M.A., and Stener-Victorin, E. (2021). Prenatal androgen exposure causes a sexually dimorphic transgenerational increase in offspring susceptibility to anxiety disorders. Translational psychiatry 11, 45. 10.1038/s41398-020-01183-9.

8. Zuchowski, Y., Dalmasso, C., Shawky, N.M., and Reckelhoff, J.F. (2021). Cardiometabolic consequences of maternal hyperandrogenemia in male offspring. Physiol Rep 9, e14941. 10.14814/phy2.14941.

9. Vink, J.M., Sadrzadeh, S., Lambalk, C.B., and Boomsma, D.I. (2006). Heritability of polycystic ovary syndrome in a Dutch twin-family study. J Clin Endocrinol Metab 91, 2100–2104. jc.2005-1494 [pii] 10.1210/jc.2005-1494.

10. Moolhuijsen, L.M.E., Zhu, J., Mullin, B.H., Pujol-Gualdo, N., Actkins, K.V., Mack, J.A., Rao, H., Trivedi, B., Kentistou, K.A., Zhao, Y., et al. (2026). Genomic analyses implicate hormonal and metabolic dysregulation in polycystic ovary syndrome. Nat Genet. 10.1038/s41588-026-02543-9.

11. Zhao, H., Xu, Y., Xue, B., Zhao, S., Zhang, M., Wu, X.K., Wang, T., Wen, Y., Li, S., Zhang, Q., et al. (2025). Multi-ancestry genome-wide association analyses of polycystic ovary syndrome. Nat Genet 57, 2669–2681. 10.1038/s41588-025-02393-x.

12. Cesta, C.E., Oberg, A.S., Ibrahimson, A., Yusuf, I., Larsson, H., Almqvist, C., D’Onofrio, B.M., Bulik, C.M., Fernandez de la Cruz, L., Mataix-Cols, D., et al. (2019). Maternal polycystic ovary syndrome and risk of neuropsychiatric disorders in offspring: prenatal androgen exposure or genetic confounding? Psychol Med, 1-9. 10.1017/S0033291719000424.

13. Stener-Victorin, E., and Deng, Q. (2025). Epigenetic inheritance of PCOS by developmental programming and germline transmission. Trends Endocrinol Metab 36, 472–481. 10.1016/j.tem.2024.12.002.

14. Peigne, M., Simon, V., Pigny, P., Mimouni, N.E.H., Martin, C., Dewailly, D., Catteau-Jonard, S., and Giacobini, P. (2023). Changes in circulating forms of anti-Muullerian hormone and androgens in women with and without PCOS: a systematic longitudinal study throughout pregnancy. Hum Reprod 38, 938–950. 10.1093/humrep/dead050.

15. Sir-Petermann, T., Maliqueo, M., Angel, B., Lara, H.E., Perez-Bravo, F., and Recabarren, S.E. (2002). Maternal serum androgens in pregnant women with polycystic ovarian syndrome: possible implications in prenatal androgenization. Hum Reprod 17, 2573–2579.

16. Zhang, Y., Hu, S., Han, S., Liu, C., Liang, X., Li, Y., Lin, Z., Qin, Y., Geng, C., Liu, Y., et al. (2025). Transgenerational inheritance of diabetes susceptibility in male offspring with maternal androgen exposure. Cell Discov 11, 14. 10.1038/s41421-025-00769-1.

17. Liu, Y., Dong, Y., Jiang, Y., Han, S., Liu, X., Xu, X., Zhu, A., Zhao, Z., Gao, Y., Zou, Y., et al. (2025). Caloric restriction prevents inheritance of polycystic ovary syndrome through oocyte-mediated DNA methylation reprogramming. Cell Metab 37, 920–935 e926. 10.1016/j.cmet.2025.01.014.

18. Tata, B., Mimouni, N.E.H., Barbotin, A.L., Malone, S.A., Loyens, A., Pigny, P., Dewailly, D., Catteau-Jonard, S., Sundstrom-Poromaa, I., Piltonen, T.T., et al. (2018). Elevated prenatal anti-Mullerian hormone reprograms the fetus and induces polycystic ovary syndrome in adulthood. Nature medicine 24, 834–846. 10.1038/s41591-018-0035-5.

19. 19. Mimouni, N.E.H., Paiva, I., Barbotin, A.L., Timzoura, F.E., Plassard, D., Le Gras, S., Ternier, G., Pigny, P., Catteau-Jonard, S., Simon, V., et al. (2021). Polycystic ovary syndrome is transmitted via a transgenerational epigenetic process. Cell Metab 33, 513–530. 10.1016/j.cmet.2021.01.004.

20. Mimouni, N.E.H., Paiva, I., Barbotin, A.L., Timzoura, F.E., Plassard, D., Le Gras, S., Ternier, G., Pigny, P., Catteau-Jonard, S., Simon, V., et al. (2021). Polycystic ovary syndrome is transmitted via a transgenerational epigenetic process. Cell Metab 33, 513–530 e518. 10.1016/j.cmet.2021.01.004.

21. Marcondes, R.R., Maliqueo, M., Fornes, R., Benrick, A., Hu, M., Ivarsson, N., Carlstrom, M., Cushman, S.W., Stenkula, K.G., Maciel, G.A.R., and Stener-Victorin, E. (2017). Exercise differentially affects metabolic functions and white adipose tissue in female letrozole- and dihydrotestosterone-induced mouse models of polycystic ovary syndrome. Mol Cell Endocrinol 448, 66–76. 10.1016/j.mce.2017.03.025.

22. Lu, H., Jiang, H., Li, C., Derisoud, E., Zhao, A., Eriksson, G., Lindgren, E., Pui, H.P., Risal, S., Pei, Y., et al. (2024). Dissecting the Impact of Maternal Androgen Exposure on Developmental Programming through Targeting the Androgen Receptor. Adv Sci (Weinh), e2309429. 10.1002/advs.202309429.

23. Felix-Soriano, E., and Stanford, K.I. (2026). Parental exercise mediates fetal metabolic and cardiac programming. Nat Rev Endocrinol 22, 262–273. 10.1038/s41574-025-01207-8.

24. van Houten, A.F., Kramer, P., McLuskey, A., Karels, B., Themmen, A., and J.A., V. (2012). Reproductive and metabolic phenotype of a mouse model of PCOS. Endocrinology 153, 0000–0000.

25. Xue, P., Wang, Z., Fu, X., Wang, J., Punchhi, G., Wolfe, A., and Wu, S. (2018). A Hyperandrogenic Mouse Model to Study Polycystic Ovary Syndrome. J Vis Exp. 10.3791/58379.

26. Manti, M., Fornes, R., Pironti, G., McCann Haworth, S., Zhengbing, Z., Benrick, A., Carlstrom, M., Andersson, D., and Stener-Victorin, E. (2020). Maternal androgen excess induces cardiac hypertrophy and left ventricular dysfunction in female mice offspring. Cardiovascular research 116, 619–632. 10.1093/cvr/cvz180.

27. Zou, K., Ping, Y., Wei, Q., Zhao, X., Wang, Y., Wu, D., Chen, L., Wang, S., and Feng, X. (2026). The Effect of Exercise on Reproductive and Metabolic Outcomes in Women With Polycystic Ovary Syndrome: A Systematic Review and Meta-Analysis. The journal of obstetrics and gynaecology research 52, e70477. 10.1111/jog.70477.

28. Oettel, M., and Mukhopadhyay, A.K. (2004). Progesterone: the forgotten hormone in men? Aging Male 7, 236–257. 10.1080/13685530400004199.

29. Cahill, K.M., Huo, Z., Tseng, G.C., Logan, R.W., and Seney, M.L. (2018). Improved identification of concordant and discordant gene expression signatures using an updated rank-rank hypergeometric overlap approach. Scientific reports 8, 9588. 10.1038/s41598-018-27903-2.

30. Shorakae, S., Jona, E., de Courten, B., Lambert, G.W., Lambert, E.A., Phillips, S.E., Clarke, I.J., Teede, H.J., and Henry, B.A. (2019). Brown adipose tissue thermogenesis in polycystic ovary syndrome. Clin Endocrinol (Oxf) 90, 425–432. 10.1111/cen.13913.

31. Guzick, D.S. (2004). Cardiovascular risk in PCOS. J Clin Endocrinol Metab 89, 3694–3695. 10.1210/jc.2004-1136.

32. Pelecha-Salvador, M., Marquez-Arrico, C.F., Fernandez-Reyes, M., Perea-Galera, L., Hermenejildo, J., Morillas, C., Sanz-Llorens, X., Hermo-Argibay, A., Victor, V.M., Lopez-Domenech, S., and Rocha, M. (2025). Autophagy and mitophagy in circulating immune cells of women with polycystic ovary syndrome: A cardiovascular perspective. Free Radic Biol Med 241, 161–170. 10.1016/j.freeradbiomed.2025.09.025.

33. Yang, L.K., Ma, W.J., Wang, X., Chen, H.R., Jiang, Y.N., and Sun, H. (2025). Apoptosis in polycystic ovary syndrome: Mechanisms and therapeutic implications. Life Sci 363, 123394. 10.1016/j.lfs.2025.123394.

34. Rahman, S.M., Schroeder-Gloeckler, J.M., Janssen, R.C., Jiang, H., Qadri, I., Maclean, K.N., and Friedman, J.E. (2007). CCAAT/enhancing binding protein beta deletion in mice attenuates inflammation, endoplasmic reticulum stress, and lipid accumulation in diet-induced nonalcoholic steatohepatitis. Hepatology 45, 1108–1117. 10.1002/hep.21614.

35. Xiao, G., Zhang, T., Yu, S., Lee, S., Calabuig-Navarro, V., Yamauchi, J., Ringquist, S., and Dong, H.H. (2013). ATF4 protein deficiency protects against high fructose-induced hypertriglyceridemia in mice. J Biol Chem 288, 25350–25361. 10.1074/jbc.M113.470526.

36. Lee, A.H., Scapa, E.F., Cohen, D.E., and Glimcher, L.H. (2008). Regulation of hepatic lipogenesis by the transcription factor XBP1. Science 320, 1492–1496. 10.1126/science.1158042.

37. Bang, I.H., Kwon, O.K., Hao, L., Park, D., Chung, M.J., Oh, B.C., Lee, S., Bae, E.J., and Park, B.H. (2019). Deacetylation of XBP1s by sirtuin 6 confers resistance to ER stress-induced hepatic steatosis. Experimental & molecular medicine 51, 1–11. 10.1038/s12276-019-0309-0.

38. Malhi, H., Bronk, S.F., Werneburg, N.W., and Gores, G.J. (2006). Free fatty acids induce JNK-dependent hepatocyte lipoapoptosis. J Biol Chem 281, 12093–12101. 10.1074/jbc.M510660200.

39. Ibrahim, S.H., Gores, G.J., Hirsova, P., Kirby, M., Miles, L., Jaeschke, A., and Kohli, R. (2014). Mixed lineage kinase 3 deficient mice are protected against the high fat high carbohydrate diet-induced steatohepatitis. Liver Int 34, 427–437. 10.1111/liv.12353.

40. Del Ben, M., Overi, D., Polimeni, L., Carpino, G., Labbadia, G., Baratta, F., Pastori, D., Noce, V., Gaudio, E., Angelico, F., and Mancone, C. (2018). Overexpression of the Vitronectin V10 Subunit in Patients with Nonalcoholic Steatohepatitis: Implications for Noninvasive Diagnosis of NASH. Int J Mol Sci 19. 10.3390/ijms19020603.

41. Liu, X.H., Qi, L.W., Alolga, R.N., and Liu, Q. (2022). Implication of the hepatokine, fibrinogen-like protein 1 in liver diseases, metabolic disorders and cancer: The need to harness its full potential. Int J Biol Sci 18, 292–300. 10.7150/ijbs.66834.

42. Sunny, N.E., Parks, E.J., Browning, J.D., and Burgess, S.C. (2011). Excessive hepatic mitochondrial TCA cycle and gluconeogenesis in humans with nonalcoholic fatty liver disease. Cell Metab 14, 804–810. 10.1016/j.cmet.2011.11.004.

43. Novoa, E., Parracho, T., Inderhees, J., Rodriguez, A., Riobello, C., Iglesias-Moure, J., Fernandez-Iglesias, A., Martinez-Martinez, S., Senra, A., Seoane, S., et al. (2026). Lack of PCK1 in hepatic stellate cells causes liver fibrosis by fueling tricarboxylic acid cycle and increasing glycolysis. Cell Metab 38, 729–745 e729. 10.1016/j.cmet.2026.01.016.

44. Koliaki, C., Szendroedi, J., Kaul, K., Jelenik, T., Nowotny, P., Jankowiak, F., Herder, C., Carstensen, M., Krausch, M., Knoefel, W.T., et al. (2015). Adaptation of hepatic mitochondrial function in humans with non-alcoholic fatty liver is lost in steatohepatitis. Cell Metab 21, 739–746. 10.1016/j.cmet.2015.04.004.

45. Nowinski, S.M., Solmonson, A., Rusin, S.F., Maschek, J.A., Bensard, C.L., Fogarty, S., Jeong, M.Y., Lettlova, S., Berg, J.A., Morgan, J.T., et al. (2020). Mitochondrial fatty acid synthesis coordinates oxidative metabolism in mammalian mitochondria. Elife 9. 10.7554/eLife.58041.

46. Kassan, A., Herms, A., Fernandez-Vidal, A., Bosch, M., Schieber, N.L., Reddy, B.J., Fajardo, A., Gelabert-Baldrich, M., Tebar, F., Enrich, C., et al. (2013). Acyl-CoA synthetase 3 promotes lipid droplet biogenesis in ER microdomains. J Cell Biol 203, 985–1001. 10.1083/jcb.201305142.

47. Herman, M.A., Peroni, O.D., Villoria, J., Schon, M.R., Abumrad, N.A., Bluher, M., Klein, S., and Kahn, B.B. (2012). A novel ChREBP isoform in adipose tissue regulates systemic glucose metabolism. Nature 484, 333–338. 10.1038/nature10986.

48. Roberts, R., Hodson, L., Dennis, A.L., Neville, M.J., Humphreys, S.M., Harnden, K.E., Micklem, K.J., and Frayn, K.N. (2009). Markers of de novo lipogenesis in adipose tissue: associations with small adipocytes and insulin sensitivity in humans. Diabetologia 52, 882–890. 10.1007/s00125-009-1300-4.

49. Pazienza, V., Panebianco, C., Rappa, F., Memoli, D., Borghesan, M., Cannito, S., Oji, A., Mazza, G., Tamburrino, D., Fusai, G., et al. (2016). Histone macroH2A1.2 promotes metabolic health and leanness by inhibiting adipogenesis. Epigenetics Chromatin 9, 45. 10.1186/s13072-016-0098-9.

50. Rountree, M.R., Bachman, K.E., and Baylin, S.B. (2000). DNMT1 binds HDAC2 and a new co-repressor, DMAP1, to form a complex at replication foci. Nat Genet 25, 269–277. 10.1038/77023.

51. Liska, O., Bohar, B., Hidas, A., Korcsmaros, T., Papp, B., Fazekas, D., and Ari, E. (2022). TFLink: an integrated gateway to access transcription factor-target gene interactions for multiple species. Database : the journal of biological databases and curation 2022. 10.1093/database/baac083.

52. Liu, Q., Li, Y., Feng, Y., Liu, C., Ma, J., Li, Y., Xiang, H., Ji, Y., Cao, Y., Tong, X., and Xue, Z. (2016). Single-cell analysis of differences in transcriptomic profiles of oocytes and cumulus cells at GV, MI, MII stages from PCOS patients. Scientific reports 6, 39638. 10.1038/srep39638.

53. Li, J., Chen, H., Gou, M., Tian, C., Wang, H., Song, X., Keefe, D.L., Bai, X., and Liu, L. (2021). Molecular Features of Polycystic Ovary Syndrome Revealed by Transcriptome Analysis of Oocytes and Cumulus Cells. Front Cell Dev Biol 9, 735684. 10.3389/fcell.2021.735684.

54. Diab, D.L., Yerian, L., Schauer, P., Kashyap, S.R., Lopez, R., Hazen, S.L., and Feldstein, A.E. (2008). Cytokeratin 18 fragment levels as a noninvasive biomarker for nonalcoholic steatohepatitis in bariatric surgery patients. Clin Gastroenterol Hepatol 6, 1249–1254. 10.1016/j.cgh.2008.07.016.

55. Go, Y., Jeong, J.Y., Jeoung, N.H., Jeon, J.H., Park, B.Y., Kang, H.J., Ha, C.M., Choi, Y.K., Lee, S.J., Ham, H.J., et al. (2016). Inhibition of Pyruvate Dehydrogenase Kinase 2 Protects Against Hepatic Steatosis Through Modulation of Tricarboxylic Acid Cycle Anaplerosis and Ketogenesis. Diabetes 65, 2876–2887. 10.2337/db16-0223.

56. Softic, S., Gupta, M.K., Wang, G.X., Fujisaka, S., O’Neill, B.T., Rao, T.N., Willoughby, J., Harbison, C., Fitzgerald, K., Ilkayeva, O., et al. (2017). Divergent effects of glucose and fructose on hepatic lipogenesis and insulin signaling. J Clin Invest 127, 4059–4074. 10.1172/JCI94585.

57. Yang, M., Zhang, D., Zhao, Z., Sit, J., Saint-Sume, M., Shabandri, O., Zhang, K., Yin, L., and Tong, X. (2020). Hepatic E4BP4 induction promotes lipid accumulation by suppressing AMPK signaling in response to chemical or diet-induced ER stress. Faseb J 34, 13533–13547. 10.1096/fj.201903292RR.

58. Kammel, A., Saussenthaler, S., Jahnert, M., Jonas, W., Stirm, L., Hoeflich, A., Staiger, H., Fritsche, A., Haring, H.U., Joost, H.G., et al. (2016). Early hypermethylation of hepatic Igfbp2 results in its reduced expression preceding fatty liver in mice. Human molecular genetics 25, 2588–2599. 10.1093/hmg/ddw121.

59. Dunn, G.A., and Bale, T.L. (2011). Maternal high-fat diet effects on third-generation female body size via the paternal lineage. Endocrinology 152, 2228–2236. 10.1210/en.2010-1461.

60. Sarker, G., Berrens, R., von Arx, J., Pelczar, P., Reik, W., Wolfrum, C., and Peleg-Raibstein, D. (2018). Transgenerational transmission of hedonic behaviors and metabolic phenotypes induced by maternal overnutrition. Translational psychiatry 8, 195. 10.1038/s41398-018-0243-2.

61. Zambrano, E., Martinez-Samayoa, P.M., Bautista, C.J., Deas, M., Guillen, L., Rodriguez-Gonzalez, G.L., Guzman, C., Larrea, F., and Nathanielsz, P.W. (2005). Sex differences in transgenerational alterations of growth and metabolism in progeny (F2) of female offspring (F1) of rats fed a low protein diet during pregnancy and lactation. J Physiol 566, 225–236. 10.1113/jphysiol.2005.086462.

62. Vargas, R., Martins, I.P., Matiusso, C.C.I., Casagrande, R.A., Zara, C.B., Huppes de Souza, A.C., Horst, W.P., Sieklicki, T.C., Becker, T.C.A., Lucredi, N.C., et al. (2022). Protein restriction during lactation causes transgenerational metabolic dysfunction in adult rat offspring. Front Nutr 9, 1062116. 10.3389/fnut.2022.1062116.

63. Morgan, C.P., and Bale, T.L. (2011). Early prenatal stress epigenetically programs dysmasculinization in second-generation offspring via the paternal lineage. J Neurosci 31, 11748–11755. 10.1523/JNEUROSCI.1887-11.2011.

64. Howerton, C.L., Morgan, C.P., Fischer, D.B., and Bale, T.L. (2013). O-GlcNAc transferase (OGT) as a placental biomarker of maternal stress and reprogramming of CNS gene transcription in development. Proc Natl Acad Sci U S A 110, 5169–5174. 10.1073/pnas.1300065110.

65. Huypens, P., Sass, S., Wu, M., Dyckhoff, D., Tschop, M., Theis, F., Marschall, S., Hrabe de Angelis, M., and Beckers, J. (2016). Epigenetic germline inheritance of diet-induced obesity and insulin resistance. Nat Genet 48, 497–499. 10.1038/ng.3527.

66. Ng, S.F., Lin, R.C., Laybutt, D.R., Barres, R., Owens, J.A., and Morris, M.J. (2010). Chronic high-fat diet in fathers programs beta-cell dysfunction in female rat offspring. Nature 467, 963–966. 10.1038/nature09491.

67. Jablonka, E. (2013). Epigenetic inheritance and plasticity: The responsive germline. Prog Biophys Mol Biol 111, 99–107. 10.1016/j.pbiomolbio.2012.08.014.

68. Peleg-Raibstein, D., Sarker, G., Litwan, K., Kramer, S.D., Ametamey, S.M., Schibli, R., and Wolfrum, C. (2016). Enhanced sensitivity to drugs of abuse and palatable foods following maternal overnutrition. Translational psychiatry 6, e911. 10.1038/tp.2016.176.

69. van Steenwyk, G., Roszkowski, M., Manuella, F., Franklin, T.B., and Mansuy, I.M. (2018). Transgenerational inheritance of behavioral and metabolic effects of paternal exposure to traumatic stress in early postnatal life: evidence in the 4th generation. Environ Epigenet 4, dvy023. 10.1093/eep/dvy023.

70. Nilsson, E., King, S.E., McBirney, M., Kubsad, D., Pappalardo, M., Beck, D., Sadler-Riggleman, I., and Skinner, M.K. (2018). Vinclozolin induced epigenetic transgenerational inheritance of pathologies and sperm epimutation biomarkers for specific diseases. PLoS One 13, e0202662. 10.1371/journal.pone.0202662.

71. Guerrero-Bosagna, C., and Skinner, M.K. (2012). Environmentally induced epigenetic transgenerational inheritance of phenotype and disease. Mol Cell Endocrinol 354, 3–8. 10.1016/j.mce.2011.10.004.

72. Zeng, H., Wu, Y., and Long, X. (2025). Cap-specific terminal N6-methyladeonsine methylation of RNA mediated by PCIF1 and possible therapeutic implications. Genes Dis 12, 101181. 10.1016/j.gendis.2023.101181.

73. Wang, S., Yang, M., Li, P., Sit, J., Wong, A., Rodrigues, K., Lank, D., Zhang, D., Zhang, K., Yin, L., and Tong, X. (2023). High-Fat Diet-Induced DeSUMOylation of E4BP4 Promotes Lipid Droplet Biogenesis and Liver Steatosis in Mice. Diabetes 72, 348–361. 10.2337/db22-0332.

74. Gulzar, H., Musson, R., Bisogno, S., Alluhaibi, L., Maximenko, A., Bik, E., Baranska, M., Depciuch, J., and Ptak, G.E. (2026). Intergenerational Transmission of Metabolic Changes in Oocytes From Aged Mice. Aging Cell 25, e70426. 10.1111/acel.70426.

75. Hohlbaum, K., Frahm, S., Rex, A., Palme, R., Thone-Reineke, C., and Ullmann, K. (2020). Social enrichment by separated pair housing of male C57BL/6JRj mice. Scientific reports 10, 11165. 10.1038/s41598-020-67902-w.

76. Ueno, H., Takahashi, Y., Mori, S., Murakami, S., Wani, K., Matsumoto, Y., Okamoto, M., and Ishihara, T. (2024). Mice Recognise Mice in Neighbouring Rearing Cages and Change Their Social Behaviour. Behav Neurol 2024, 9215607. 10.1155/2024/9215607.

77. Souza-Tavares, H., Santana-Oliveira, D.A., Vasques-Monteiro, I.M.L., Silva-Veiga, F.M., Mandarim-de-Lacerda, C.A., and Souza-Mello, V. (2024). Exercise enhances hepatic mitochondrial structure and function while preventing endoplasmic reticulum stress and metabolic dysfunction-associated steatotic liver disease in mice fed a high-fat diet. Nutr Res 126, 180–192. 10.1016/j.nutres.2024.04.002.

78. Alves-Wagner, A.B., Kusuyama, J., Nigro, P., Ramachandran, K., Makarewicz, N., Hirshman, M.F., and Goodyear, L.J. (2022). Grandmaternal exercise improves metabolic health of second-generation offspring. Mol Metab 60, 101490. 10.1016/j.molmet.2022.101490.

79. Bae-Gartz, I., Kasper, P., Grossmann, N., Breuer, S., Janoschek, R., Kretschmer, T., Appel, S., Schmitz, L., Vohlen, C., Quaas, A., et al. (2020). Maternal exercise conveys protection against NAFLD in the offspring via hepatic metabolic programming. Scientific reports 10, 15424. 10.1038/s41598-020-72022-6.

80. Stevanovic-Silva, J., Beleza, J., Coxito, P., Pereira, S., Rocha, H., Gaspar, T.B., Gartner, F., Correia, R., Martins, M.J., Guimaraes, T., et al. (2021). Maternal high-fat high-sucrose diet and gestational exercise modulate hepatic fat accumulation and liver mitochondrial respiratory capacity in mothers and male offspring. Metabolism 116, 154704. 10.1016/j.metabol.2021.154704.

81. Stevanovic-Silva, J., Beleza, J., Coxito, P., Rocha, H., Gaspar, T.B., Gartner, F., Correia, R., Fernandes, R., Oliveira, P.J., Ascensao, A., and Magalhaes, J. (2022). Exercise performed during pregnancy positively modulates liver metabolism and promotes mitochondrial biogenesis of female offspring in a rat model of diet-induced gestational diabetes. Biochim Biophys Acta Mol Basis Dis 1868, 166526. 10.1016/j.bbadis.2022.166526.

82. da Silva Rodrigues, G., da Silva Sobrinho, A.C., Pinto, A.P., Lione, R., de Sousa Neto, I., and da Silva, A.S.R. (2026). Paternal preconception exercise and sperm epigenetic mechanisms: a systematic review on offspring health. Epigenomics 18, 217–229. 10.1080/17501911.2026.2620390.

83. Yang, F.T., Esteves, J.V., Baer, L.A., Pinckard, K.M., Verosky, B.G., Togliatti, O.A., Burkhart, C., Alzuhaili, S.A., Seculov, N.P., Gur, T.L., and Stanford, K.I. (2026). Distinct Effects of Maternal Stress and Exercise on Offspring Metabolic Health. Faseb J 40, e71742. 10.1096/fj.202600159R.

84. Prentice, D., Bingaman, S.S., Ural, S., Menon, P., Silberman, Y., Browning, K.N., and Arnold, A.C. (2026). Maternal exercise is associated with a shift in adiposity distribution and improved markers of adipose health in offspring in mice. Pregnancy (Hoboken) 2. 10.1002/pmf2.70237.

85. Munoz, C., Canal, C., Vizueta, J., and Sanchis, P. (2026). Regular parental pre-mating exercise reduces offspring white adiposity and is associated with hypothalamic neurodevelopmental changes during lactation. Mol Metab 108, 102359. 10.1016/j.molmet.2026.102359.

86. Teede, H.J., Tay, C.T., Laven, J.J.E., Dokras, A., Moran, L.J., Piltonen, T.T., Costello, M.F., Boivin, J., Redman, L.M., Boyle, J.A., et al. (2023). Recommendations From the 2023 International Evidence-based Guideline for the Assessment and Management of Polycystic Ovary Syndrome. J Clin Endocrinol Metab 108, 2447–2469. 10.1210/clinem/dgad463.

87. Sabag, A., Patten, R.K., Moreno-Asso, A., Colombo, G.E., Dafauce Bouzo, X., Moran, L.J., Harrison, C., Kazemi, M., Mousa, A., Tay, C.T., et al. (2024). Exercise in the management of polycystic ovary syndrome: A position statement from Exercise and Sports Science Australia. J Sci Med Sport 27, 668–677. 10.1016/j.jsams.2024.05.015.

88. Macleod, D.J., Sharpe, R.M., Welsh, M., Fisken, M., Scott, H.M., Hutchison, G.R., Drake, A.J., and van den Driesche, S. (2010). Androgen action in the masculinization programming window and development of male reproductive organs. International journal of andrology 33, 279–287. 10.1111/j.1365-2605.2009.01005.x.

89. Nilsson, M.E., Vandenput, L., Tivesten, A., Norlen, A.K., Lagerquist, M.K., Windahl, S.H., Borjesson, A.E., Farman, H.H., Poutanen, M., Benrick, A., et al. (2015). Measurement of a Comprehensive Sex Steroid Profile in Rodent Serum by High-Sensitive Gas Chromatography-Tandem Mass Spectrometry. Endocrinology 156, 2492–2502. 10.1210/en.2014-1890.

90. Mehlem, A., Hagberg, C.E., Muhl, L., Eriksson, U., and Falkevall, A. (2013). Imaging of neutral lipids by oil red O for analyzing the metabolic status in health and disease. Nature protocols 8, 1149–1154. 10.1038/nprot.2013.055.

91. Clark, S.J., Argelaguet, R., Kapourani, C.A., Stubbs, T.M., Lee, H.J., Alda-Catalinas, C., Krueger, F., Sanguinetti, G., Kelsey, G., Marioni, J.C., et al. (2018). scNMT-seq enables joint profiling of chromatin accessibility DNA methylation and transcription in single cells. Nature communications 9, 781. 10.1038/s41467-018-03149-4.

92. Janjic, A., Wange, L., Bagnoli, J., Geuder, J., Richter, D., Vieth, B., Vick, B., Jeremias, I., Ziegenhain, C., Hellmann, I., and Enard, W. (2022). Prime-seq, efficient and powerful bulk RNA sequencing. Genome biology 23. 10.1186/s13059-022-02660-8.

