## Supplementary figures for "Exercise Attenuates Oocyte-Mediated Transgenerational Transmission of Polyendocrine Metabolic Ovarian Syndrome-Like Traits in Mice"

### Supplementary Information

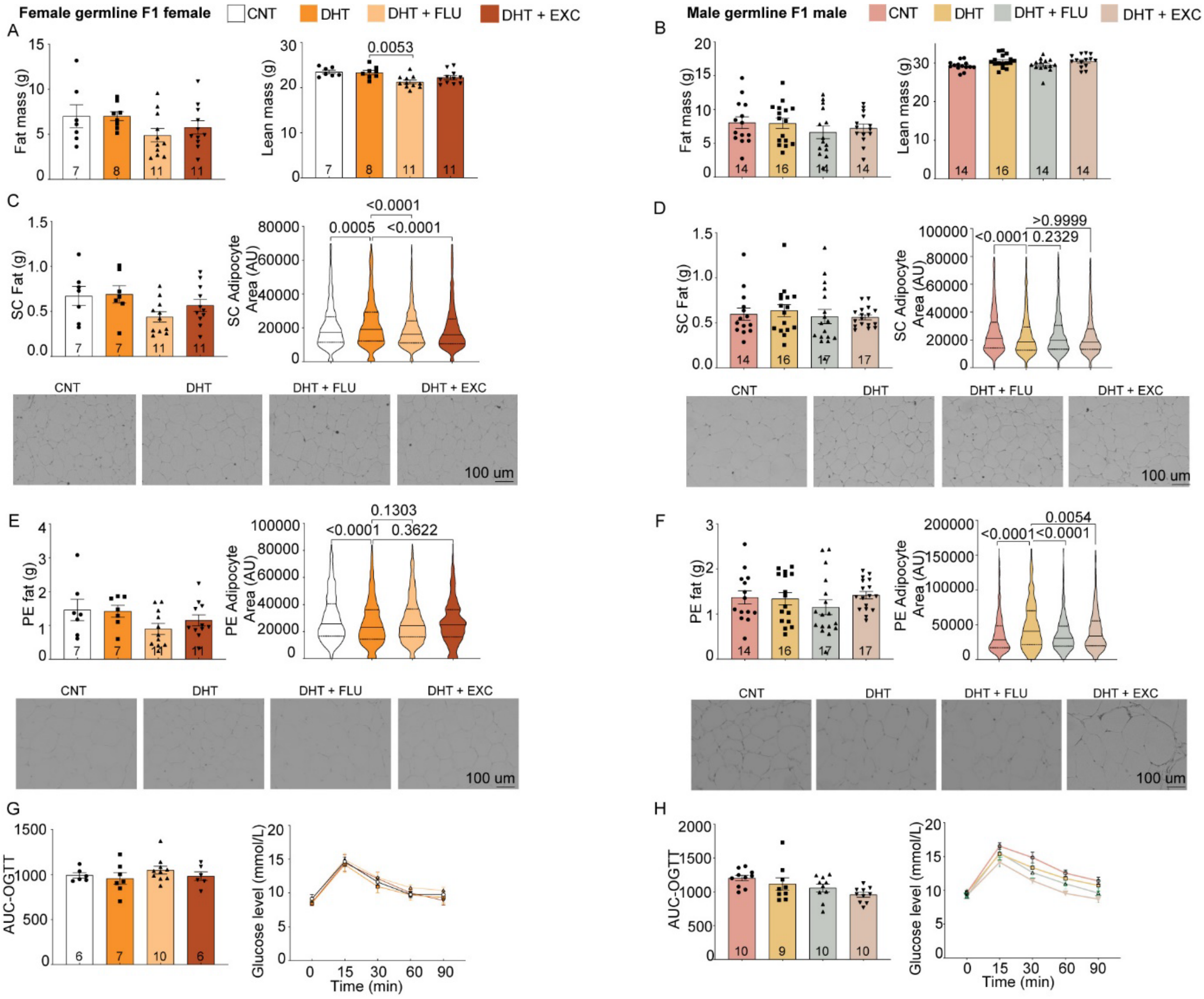


**Supplementary Fig. 1 Body composition and glucose homeostasis of F1 male and female germline offspring**

**A)** Body composition (fat and lean mass) of F1 females tested with EchoMRI. **B)** Body composition (fat and lean mass) of F1 males tested with EchoMRI. **C)** F1 female SC fat depot weight at dissection, adipocyte size (Control = 5, DHT = 5, DHT + flutamide = 5, DHT + exercise = 4) and representative images of the hematoxylin-eosin-stained SC adipocytes. **D)** F1 male SC fat depot weight at dissection, adipocyte size (Control = 5, DHT = 5, DHT + flutamide = 5, DHT + exercise = 4) and representative images of hematoxylin-eosin-stained SC adipocytes. **E)** F1 female PE fat depot weight at dissection, adipocyte size (Control = 5, DHT = 4, DHT + flutamide = 4, DHT + exercise = 3) and representative images of hematoxylin-eosin-stained PE adipocytes. **F)** F1 male PE fat depot weight at dissection, adipocyte size (Control = 6, DHT = 5, DHT + flutamide = 4, DHT + exercise = 5) and representative images of hematoxylin-eosin-stained PE adipocytes. **G)** F1 female OGTT with calculated AUC and glucose measurement during the test period. **H)** F1 male OGTT results with calculated AUC and glucose measurement during the test period.

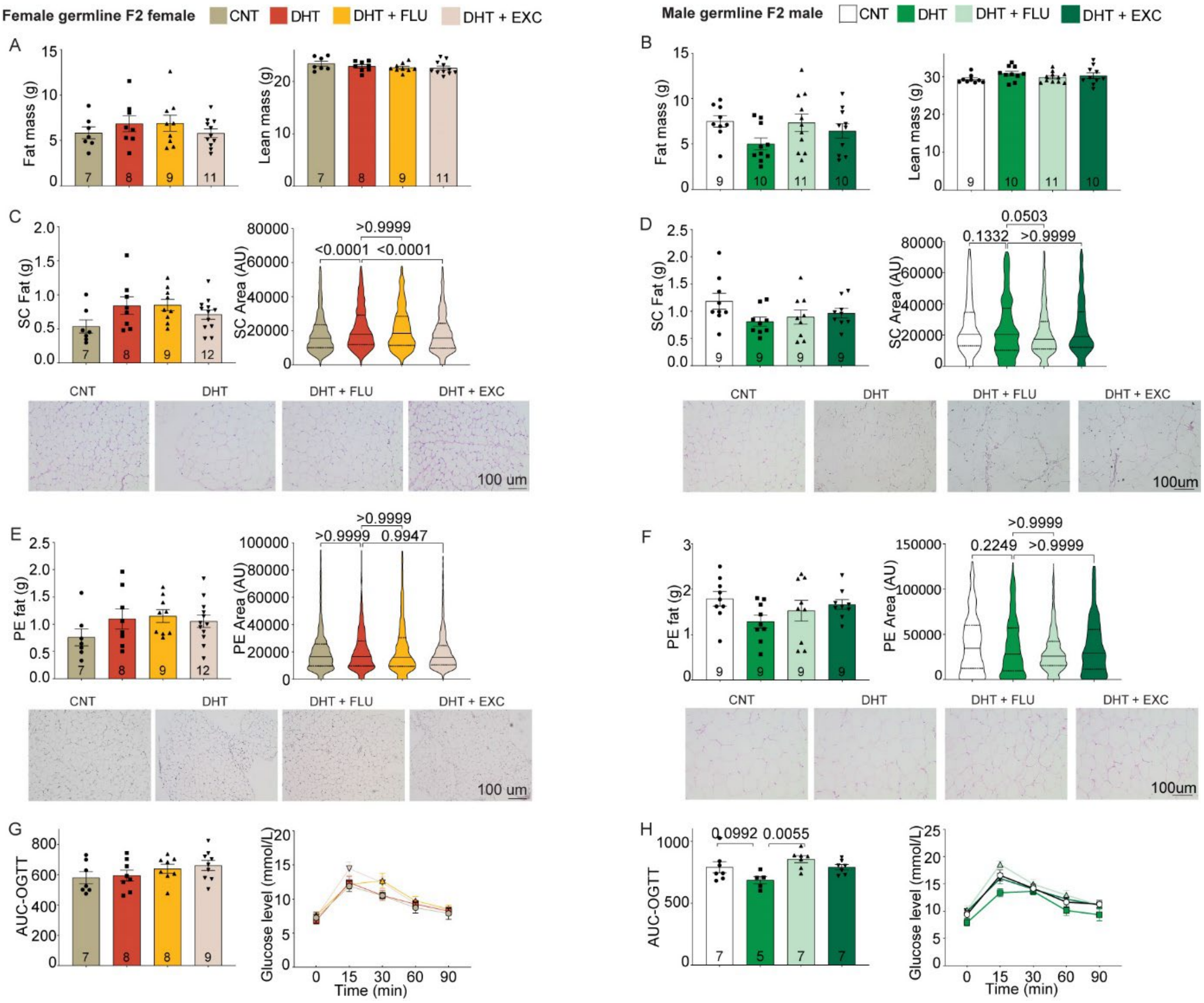



**Supplementary Fig. 2 Body composition and glucose homeostasis of fF2 female and mF2 male offspring**

**A)** Body composition (fat and lean mass) of fF2 females tested with EchoMRI. **B)** Body composition (fat and lean mass) of mF2 males tested with EchoMRI. **C)** fF2 female SC fat depot weight at dissection, adipocyte size (Control = 5, DHT = 5, DHT + flutamide = 5, DHT + exercise = 4) and representative images of hematoxylin-eosin-stained SC adipocytes. **D)** mF2 male SC fat depot weight at dissection, adipocyte size (Control = 5, DHT = 5, DHT + flutamide = 5, DHT + exercise = 5) and representative images of hematoxylin-eosin-stained SC adipocytes. **E)** fF2 female PE fat depot weight at dissection, adipocyte size (Control = 5, DHT = 5, DHT + flutamide = 5, DHT + exercise = 4) and representative images of hematoxylin-eosin-stained PE adipocytes. **F)** mF2 male PE fat depot weight at dissection, adipocyte size (Control = 5, DHT = 4, DHT + flutamide = 5, DHT + exercise = 4) and representative images of hematoxylin-eosin-stained PE adipocytes. **G)** fF2 female OGTT with calculated AUC and glucose measurement during the test period. **H)** mF2 male OGTT with calculated AUC and glucose measurement during the test period.

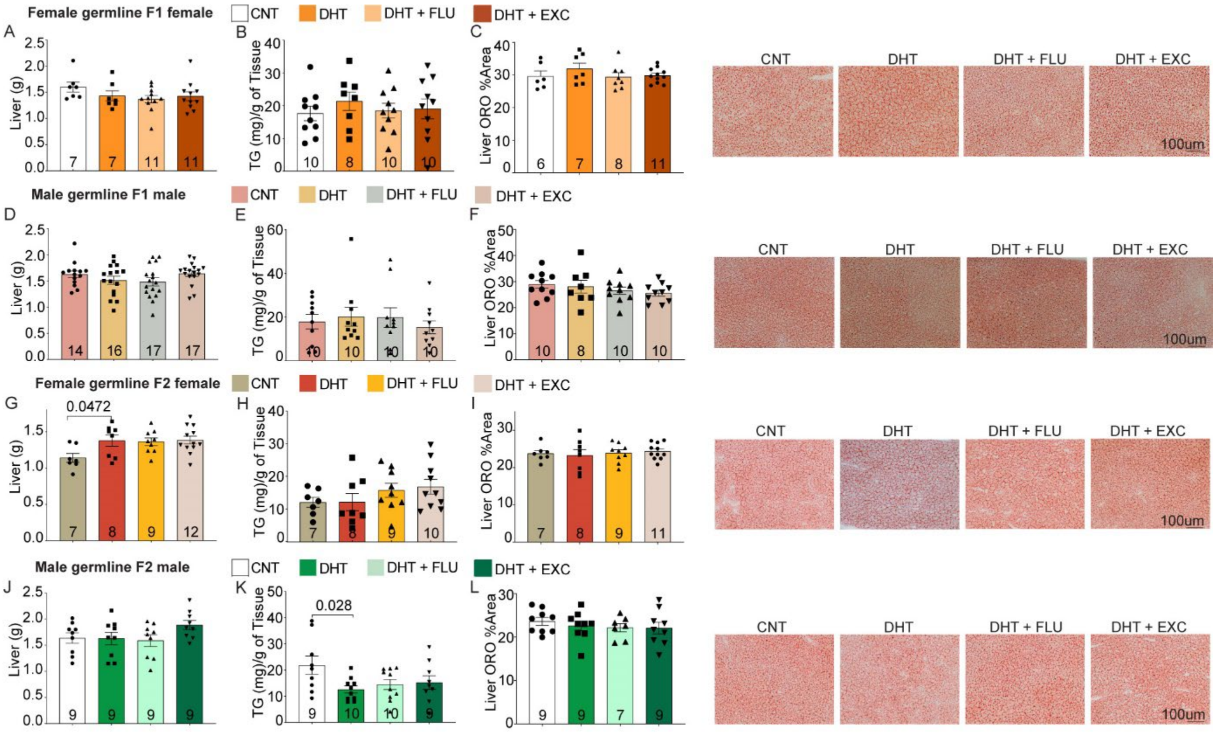


**Supplementary Fig. 3 Liver lipid content analysis of male and female germline offspring**
**A)** F1 female dissected liver weight. **B)** F1 female measured liver triglyceride (TG) level. **C)** Measurement of liver lipid droplet area percentage from ORO staining in F1 female and representative liver ORO staining images. **D)** F1 male dissected liver weight. **E)** F1 male measured liver triglyceride (TG) level. **F)** Measurement of liver lipid droplet area percentage from ORO staining in F1 male and representative liver ORO staining images. **G)** fF2 female dissected liver weight. **H)** fF2 female measured liver triglyceride (TG) level. **I)** Measurement of liver lipid droplet area percentage from ORO staining in fF2 female and representative liver ORO staining images. **J)** mF2 male dissected liver weight. **K)** mF2 male measured liver triglyceride (TG) level. **L)** Measurement of liver lipid droplet area percentage from ORO staining in mF2 male and representative liver ORO staining images.

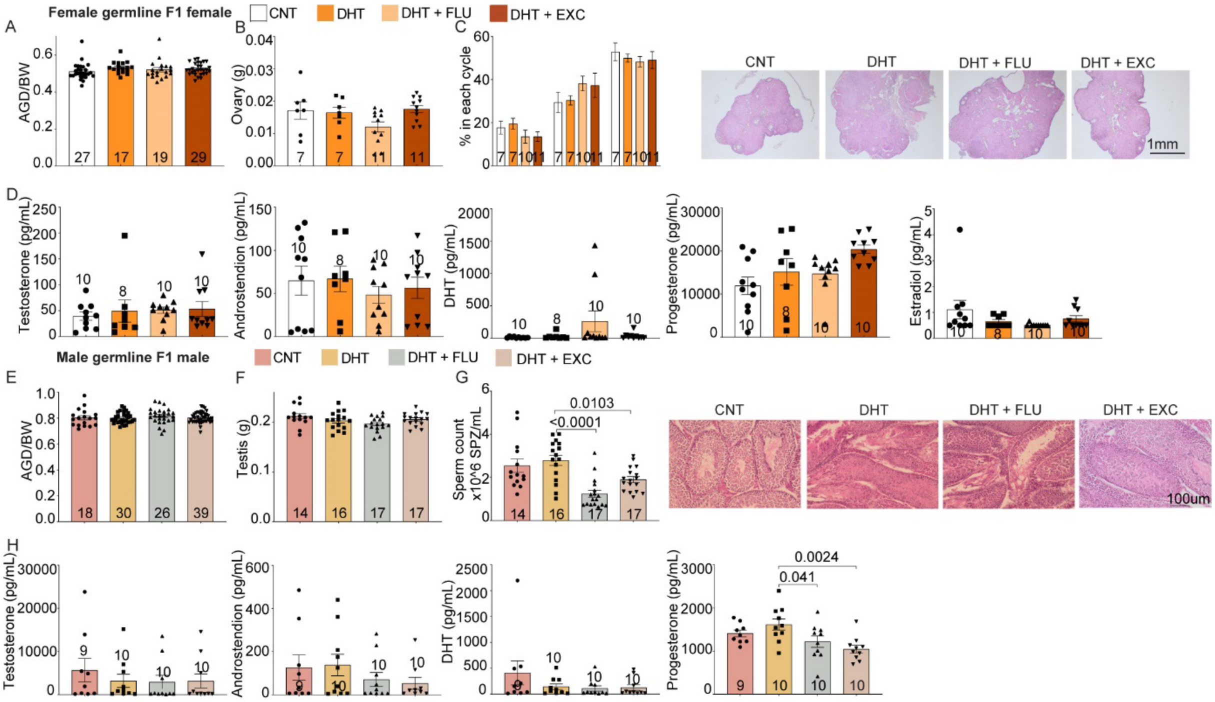


**Supplementary Fig. 4 Reproductive and serum hormone profile for F1 male and female offspring.**

**A)** Anogenital distance (AGD) normalized by body weight in F1 females. **B)** Dissected ovary weight in F1 female offspring. **C)** F1 female offspring estrus cyclicity and representative hematoxylin-eosin-stained images of ovarian morphology. **D)** F1 female serum testosterone, androstenedione, DHT, progesterone and estradiol level measured by GC-MS (Control = 10, DHT = 8, DHT + flutamide = 10, DHT + exercise = 10). **E)** AGD normalized by body weight in F1 males. **F)** Dissected testes weight result in F1 male offspring. **G)** F1 male offspring motile sperm count and representative hematoxylin-eosin-stained images of testes morphology. **H)** F1 male serum testosterone, androstenedione, DHT and progesterone concentrations measured by GC-MS (Control = 9, DHT = 10, DHT + flutamide = 10, DHT + exercise = 10).

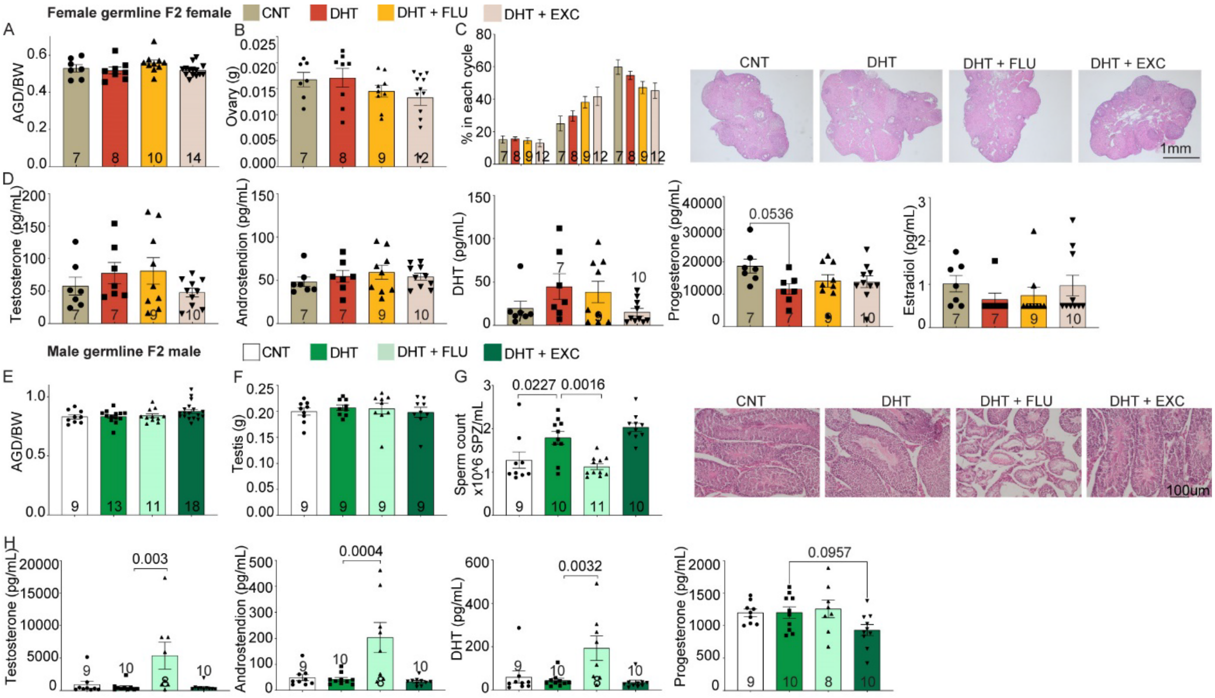


**Supplementary Fig. 5 Reproductive and serum hormone profile for fF2 female and mF2 male offspring**

**A)** AGD normalized by body weight in fF2 females. **B)** Dissected ovary weight result in fF2 female offspring. **C)** fF2 female offspring estrus cyclicity and representative hematoxylin-eosin-stained images of ovarian morphology. **D)** fF2 female serum testosterone, androstenedione, DHT, progesterone and estradiol concentrations measured by GC-MS (Control = 7, DHT = 7, DHT + flutamide = 9, DHT + exercise = 10). **E)** AGD normalized by body weight in mF2 males. **F)** Dissected testes weight result in mF2 male offspring. **G)** mF2 male offspring motile sperm count and representative hematoxylin-eosin-stained images of testes morphology. **H)** mF2 male serum testosterone, androstenedione, DHT, and progesterone level measured by GC-MS (Control = 9, DHT = 10, DHT + flutamide = 8, DHT + exercise = 10).

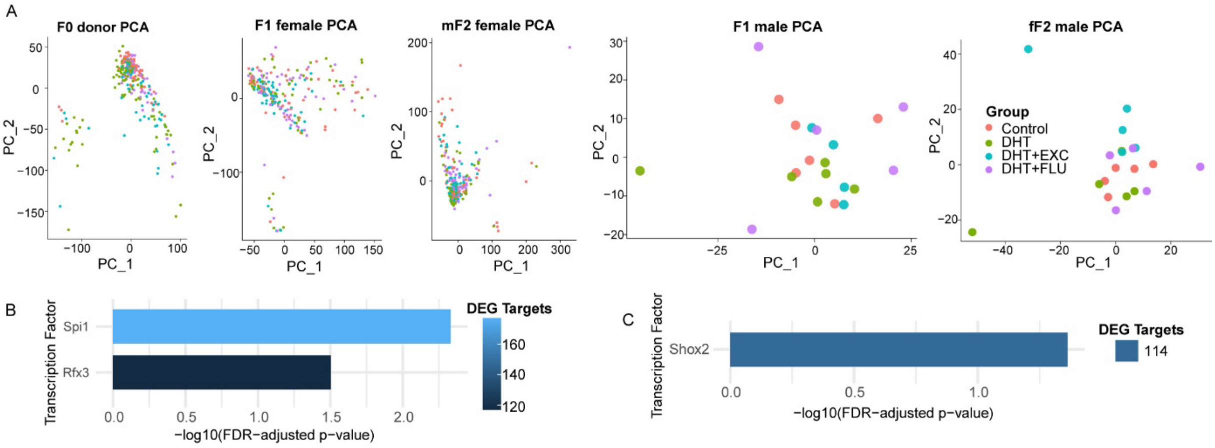


**Supplementary Fig. 6 Transcriptomic alterations in offspring germ cells**

**A)** Principal component analysis (PCA) results of the first 2 components for F0, F1 and mF2 oocyte scRNA sequencing analysis and F1 and fF2 sperm bulk RNA sequencing analysis. **B)** Bar plot showing the amount of DEGs that are regulated by the transcription factors detected among the DEGs from DHT *vs* Control comparison in fF2 male sperms. **C)** Bar plot showing the amount of DEGs that are regulated by the transcription factor detected among the DEGs from DHT *vs* Control comparison in mF2 female oocytes. For figure **B** and **C**, P value is calculated from Fischer’s exact test for enrichment analysis.

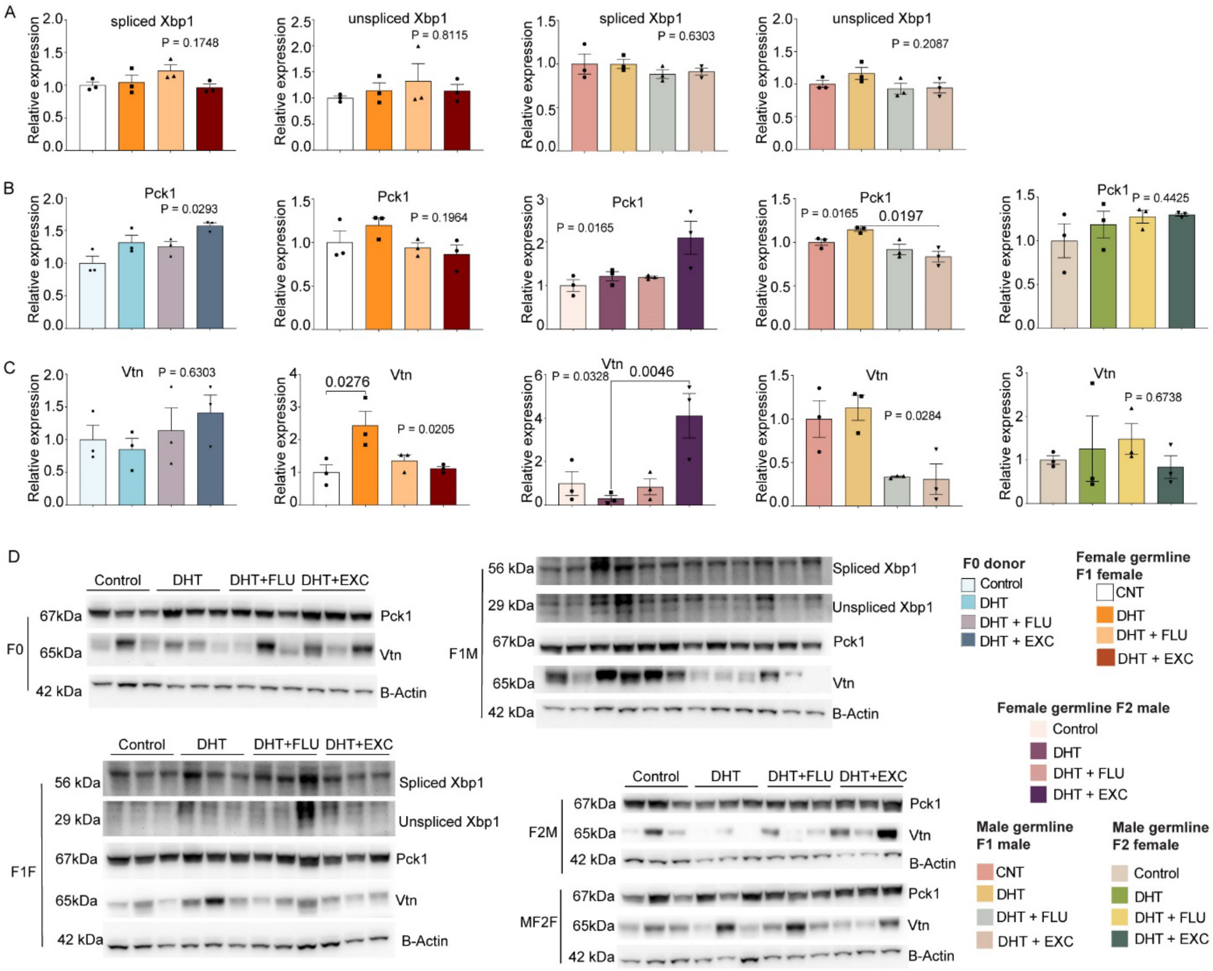


**Supplementary Fig. 7 Detected protein levels of *Xbp1, Pck1* and *Vtn* in the female and male germline livers.**

**A)** Western blotting results of the relative expression level of spliced and unspliced Xbp1 in F1F and F1M livers. **B)** Western blot results of the relative expression level of Pck*1* and **C)** Vtn in livers of mice from male and female germline. **D)** Detected Western blotting of Xbp1, Pck1 and Vtn. The graphs show the densitometric quantification of the proteins, after subtraction from housekeeping protein, normalized to control.

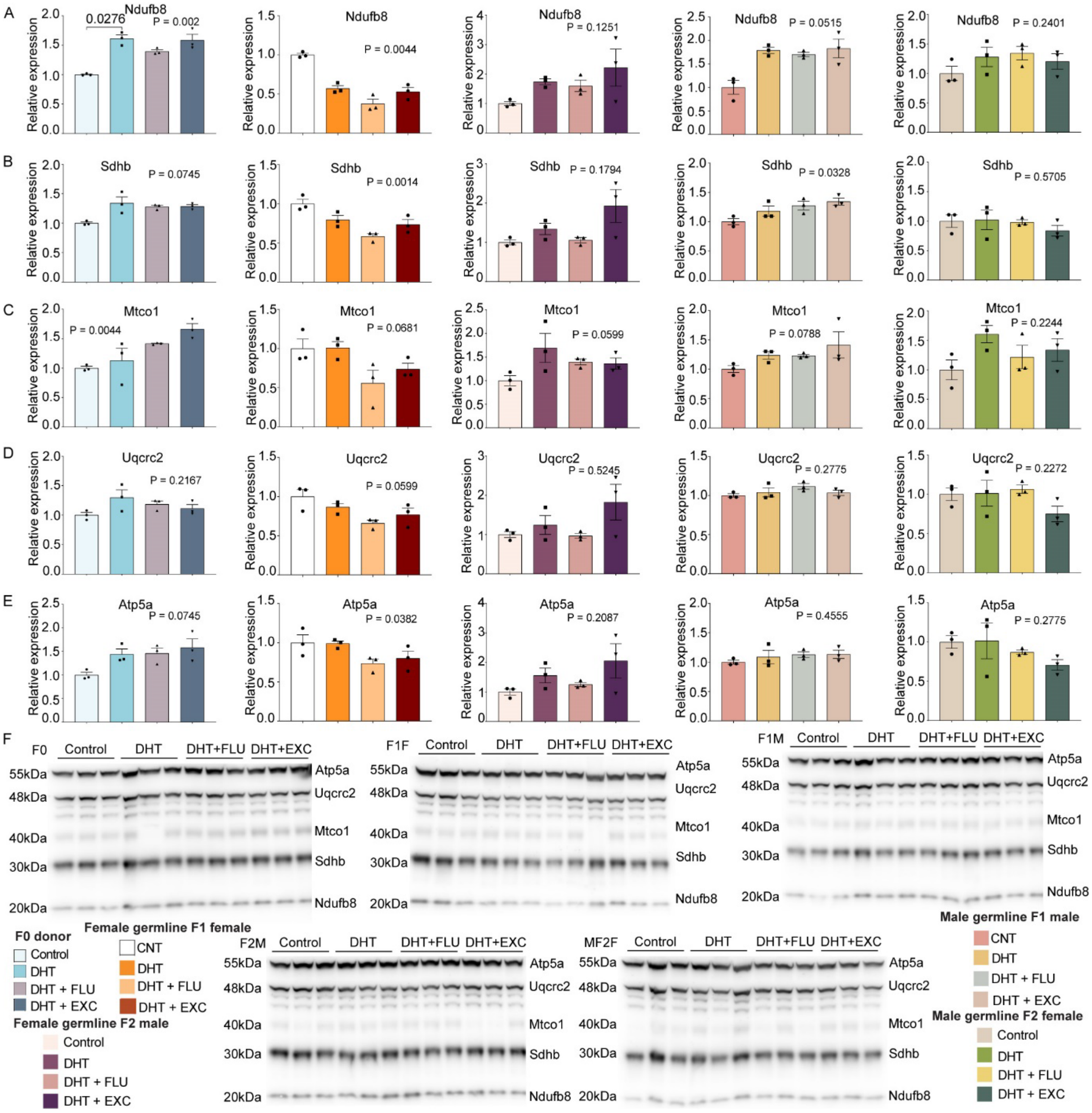


**Supplementary Fig. 8 Detected protein levels of 5 OXPHOS subunits in the female and male germline livers.**

**A)** Western blotting results of the relative expression level of Ndufb8, **B)** Sdhb, **C)** Mtco1, **D)** Uqcrc2 and **E)** Atp5a in the livers of mice from female and male germline. **F)** Detected Western blotting of all OXPHOS subunit proteins. The graphs show the densitometric quantification of the proteins, after subtraction from housekeeping protein, normalized to control.
